# Integrated Stress Response Inhibition Attenuates Lung Fibrosis in Distinct Models of Alveolar Epithelial Dysfunction

**DOI:** 10.64898/2026.12.18.774537

**Authors:** Lauren N. Booth, Sarah Schaefer, Rejani B. Kunjamma, Yaniv Tomer, Rachna Dherwani, Anit Shah, Evangelia Malahias, Luis Rodriguez, Kathyayini Sivasubramanian, Evan T Hoffman, Willy Roque Barboza, Xiumin Wu, Tian-Quan Cai, Johannes Riegler, Michael F. Beers, Carmela Sidrauski, Jeremy Katzen

**Affiliations:** Calico Life Sciences LLC, South San Francisco, CA, USA; Pulmonary, Allergy, and Critical Care Division, Department of Medicine, Perelman School of Medicine at the University of Pennsylvania, Philadelphia, PA 19104, USA; PENN-CHOP Lung Biology Institute, Perelman School of Medicine at the University of Pennsylvania, Philadelphia, PA 19104, USA

**Keywords:** Lung fibrosis, Alveolar epithelium, Integrated Stress Response

## Abstract

Pulmonary fibrosis (PF) initiates from alveolar epithelial cell intrinsic dysfunction or extrinsic stimuli that converge on fibrotic remodeling and lung function loss. Identifying pharmacologically targetable upstream pathways that are common to the diverse initiating stimuli is important to advance PF treatments. Here, we have compared two different models of PF: the exogenous bleomycin lung injury model and the alveolar epithelial cell-intrinsic BRICHOS model of misfolded surfactant protein C. Despite different initiating events, both murine models as well as human PF converged on the integrated stress response (ISR) in the alveolar epithelia. The ISR, and proteostatic stress more broadly, has been identified as an important upstream trigger of fibrosis in multiple organs. We show for the first time in the BRICHOS model that pharmacological ISR inhibition with the small molecule 2BAct reduced fibrosis, improved lung function, partially restored cellular profiles to a homeostatic state, and attenuated fibrotic remodeling transcriptional programs and cell-cell communication. Similarly, in the bleomycin model, we gain mechanistic insights into the ways in which ISR attenuation prevents or reverses fibrotic changes. We identified several pathways such as Spp1/osteopontin signaling that were common to both models and were reduced by ISR inhibition. However, as expected for models with different initiating insults, many of the specific transcriptional and cellular responses to both the injury and ISR inhibition were unique to each model. Our findings show that alveolar epithelial ISR is a convergent response during lung fibrosis, but that the upstream mechanism of epithelial dysfunction can shape how attenuating the ISR returns the fibrotic lung to homeostasis.

## Introduction

Pulmonary Fibrosis (PF) is a progressive lung disease histopathologically characterized by aberrant distal lung epithelial cells and fibroblastic foci of extracellular matrix-producing fibroblasts.(1) The aberrant epithelium in the PF lung and in murine preclinical models of fibrotic remodeling contain aberrant and transitional epithelial states expressing cytokeratins and enriched in fibrotic mediators, which develop a fibrogenic interactome with the stroma.(2–11) Cells in this state have been identified in the lungs of patients with preclinical disease and early fibrotic remodeling, suggesting they have an active role in the initiation of the disease.(12) Understanding why distal lung epithelial cells enter and become stuck in this cell state is critical to stopping the propagation of a fibrotic response.

We and others have modeled how disruption of alveolar epithelial type 2 (AT2) cell proteostasis is an upstream driver of lung fibrosis. Recent work showing spontaneous lung fibrosis from both AT2-specific knockout of the protein chaperone *Bip*,(13) ubiquitin-proteasome system disruption with AT2-specific cullin 3 (*Cul3*) deletion,(14) and our model of clinical misfolding BRICHOS class mutations in the AT2-restricted *SFTPC* gene(2, 15, 16) support the proximal position of disrupted proteostasis in alveolar epithelial cells in the fibrogenic process. However, beyond these genetic models that inflict substantial AT2 proteostatic stress, disrupted proteostasis is a hallmark of transitional and aberrant alveolar epithelium in both the bleomycin model of exogenous epithelial injury and activation and viral lung injury and fibrotic remodeling models.(17–20) These findings suggest that disrupted alveolar epithelial proteostasis is a convergent response, linking multiple antecedent epithelial injuries and activations to the development of a pathological transitional cell state.

The consequence of this proteostatic disruption is activation of an unfolded protein response (UPR) and ISR.(21) We and others have shown the critical role of AT2 IRE1a signaling in this initial fibrogenic response,(19, 22, 23) and the ISR and ATF6 arms have also been implicated in PF pathogenesis. PERK is one of four eIF2α kinases that can activate the integrated stress response (ISR), leading to reduced global protein synthesis and increased translation of a subset of transcripts encoding ISR transcription factors (*i.e.* ATF4, ATF5, and CHOP) that promote metabolic rewiring(24) (25). In addition to ER stress, mitochondrial dysfunction, ribosome stalling and dsRNA lead to activation of the eIF2 α kinases HRI, GCN2 and PKR, respectively. While activation of this manifold input pathway is an initially adaptive response to proteostatic stress, in the setting of a sustained ISR, a maladaptive response can occur. The ISR can be inhibited with small molecules, including ISRIB(26) and 2BAct, an analog of ISRIB with superior *in vivo* pharmacokinetic properties,(27, 28). These drugs inhibit the ISR irrespective of the insult because its mechanism of action consists of allosterically antagonizing inhibition of eIF2B by stress-induced phosphorylated eIF2α. In preclinical models of neurodegenerative disease(28–31) and in the bleomycin and asbestos models of lung fibrosis,(32, 33) pharmacological inhibition of the ISR reduces the pathological response. In the lung, activation of the ISR has been implicated in AT2 cells entering and persisting in the transitional cell state.(34, 35) However, the context for how a sustained ISR can be inhibited to alleviate the multicellular orchestration of lung fibrosis is largely unexplored.

To understand the context of ISR activation during lung fibrogenesis, we harnessed the *Sftpc* BRICHOS model based on a human pathogenic variant that causes misfolding surfactant protein C proprotein (proSP-C) and severe disruption of AT2 proteostasis(16) and the bleomycin model of exogenous epithelial injury and activation. While both models result in fibrotic remodeling, in the BRICHOS model non-resolving fibrosis develops because of continuous production of misfolded proSP-C that activates an unfolded protein response and ISR in AT2 cells whereas in the bleomycin model a single insult to the lung in young animals causes fibrosis that resolves over time. We provide the first transcriptomic comparison of these two models of lung fibrosis and find that ISR activation in the epithelium is shared across both and find that 2BAct improved fibrotic outcomes in both models, even though the antecedent insults differ. We also find an ISR high state in aberrant alveolar epithelial cells in IPF patients underscoring the translatability of this finding. Fosigotifator, an eIF2B activator analog with good pharmacokinetic properties in humans, is currently being interrogated in the clinic and may provide a new therapeutic avenue across multiple lung fibrogenesis diseased states.(36)

## Results

### Transcriptomics reveals distinct and overlapping alterations in the bleomycin and BRICHOS models of pulmonary fibrosis

To identify shared cell states and molecular signatures across distinct models of pulmonary fibrosis, we generated and analyzed single-nuclei transcriptomic data from the bleomycin model of lung injury and fibrotic remodeling (Bleo) and single-cell transcriptomic data from the *Sftpc* BRICHOS mutation (BRICHOS) model of AT2 dysfunction and fibrosis. On day 14 following a single 0.5U/kg dose of intratracheal bleomycin (or equal volume PBS), nuclei were isolated for single-nuclei RNA sequencing (snRNAseq). For the BRICHOS model, BRICHOS and wild type (WT) mice were given weekly tamoxifen by oral gavage as previously described,(2) cells were isolated for single-cell RNA sequencing (scRNAseq) on day 42 when dense fibrotic remodeling and high levels of collagen expression are present. Cells from each model were annotated based on marker gene expression, and we found representation of most previously described cell types/states in each model (**Supplemental Figure 1 and 2**). Within each cell compartment from these models we saw segregation of cells from the fibrotic lungs (Bleo and BRICHOS, respectively) and the control lungs (PBS and WT, respectively) (**Figure 1A, B, F, G**).

**Figure 1:**
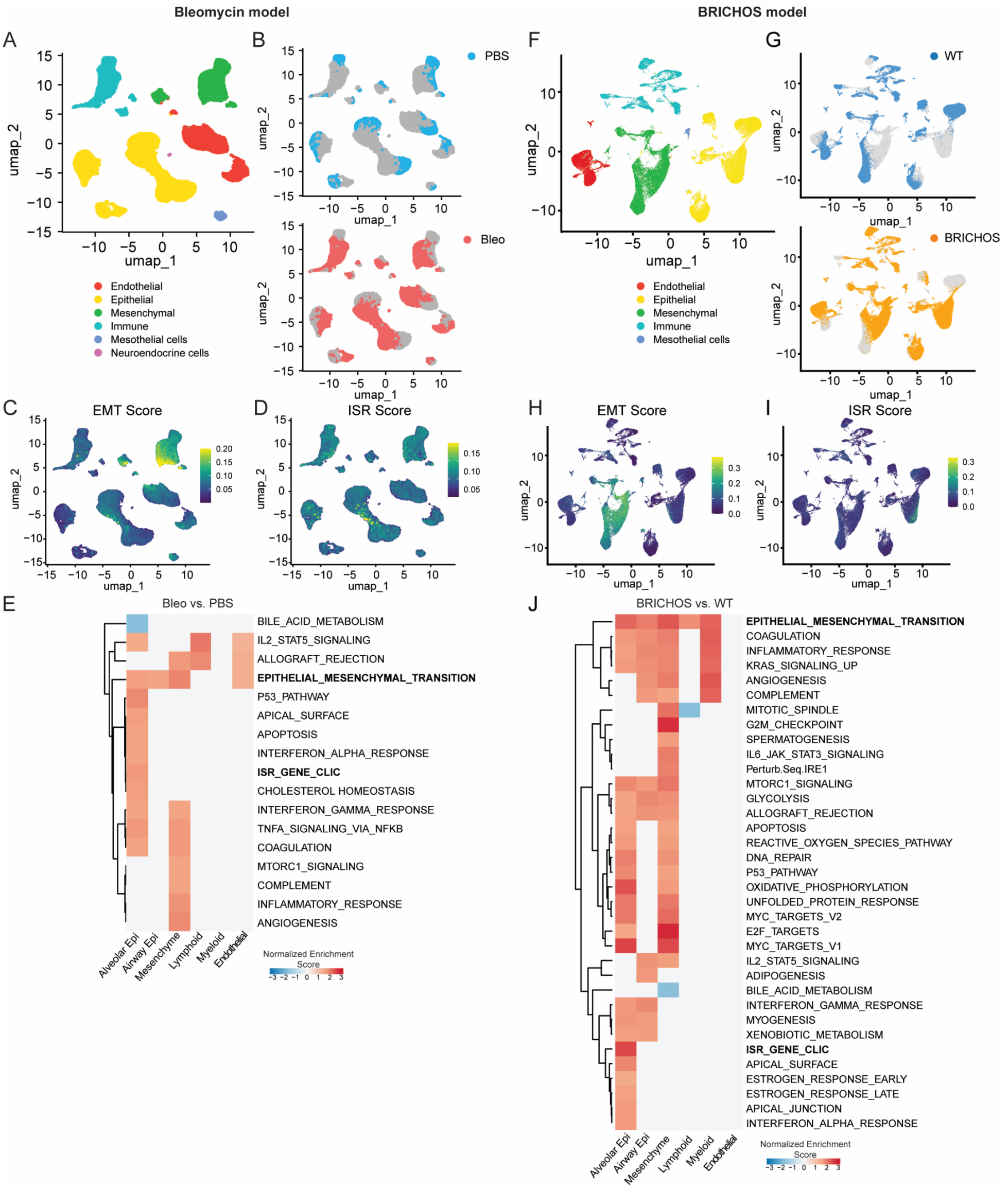
Single-cell profiling of Bleomycin-induced injury and BRICHOS mutant mice reveals compartment-specific transcriptomic remodeling and activation of the integrated stress response. (**A**) UMAPs of snRNA-seq of lung cells from mice 14 days after intratracheal instillation of 0.5U/kg bleomycin (Bleo) or PBS colored by compartment and (**B**) condition. (**C**) Feature plots showing expression of EMT gene score calculated by UCell. (**D**) Feature plots showing expression of the ISR gene scores calculated by UCell. (**E**) Heatmap of normalized enrichment scores comparing Bleo to PBS using Gene Set Enrichment Analysis (GSEA) and the Hallmarks gene sets. Only significant results are shown (adjusted p-value < 0.05). (**F**) UMAPs of scRNA-seq of lung cells from WT and BRICHOS mice on day 42 after the start of weekly tamoxifen colored by compartment and (**G**) genotype. (**H**) Feature plots showing expression of the EMT gene score calculated by UCell. (**I**) Feature plots showing expression of the ISR gene scores calculated by UCell. (**J**) Heatmap of normalized enrichment scores comparing BRICHOS to WT using GSEA and the Hallmarks gene sets. Only significant results are shown (adjusted p-value < 0.05).

**Figure 2:**
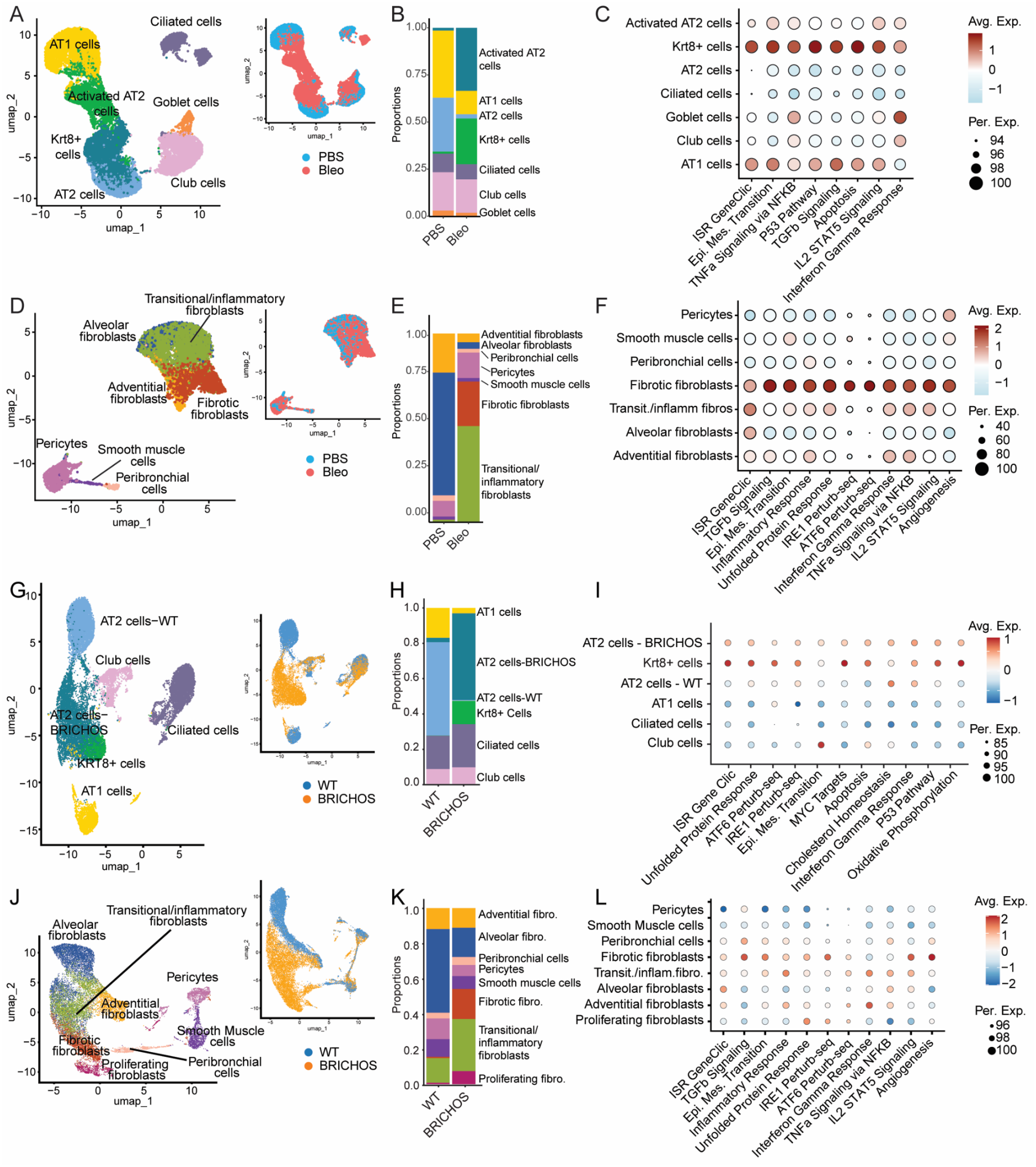
Activation of the integrated stress response and epithelial-mesenchymal transition pathways characterizes epithelial and mesenchymal remodeling in Bleo-injured and BRICHOS mutant murine lungs. (**A**) UMAP of the epithelial cells from mouse lungs (n = 2) 14 days after IT PBS or bleomycin shows separation of nuclei transcriptomes by cell type (left) and treatment (right). (**B**) Stacked bar graphs showing the proportions of epithelial cell types in the PBS and Bleo treated lungs. (**C**) Dot plot showing UCell scores for selected gene sets for each epithelial cell type. The results for PBS and Bleo treated lungs are combined. (**D**) UMAP of the mesenchymal cells from mouse lungs 14 days after IT PBS or bleomycin colored by cell type (left) and treatment (right). (**E**) Proportions of mesenchymal cell types in the PBS vs. Bleo injured mouse lung. (**F**) Dot plot displaying UCell scores for selected gene sets expressed by mesenchymal cells. (**G**) UMAP of the epithelial cells from WT (n=3) or BRICHOS mouse lungs (n = 4) at day 42 with separation of cellular transcriptomes by cell type (left) and treatment (right). (**H**) Stacked bar graphs showing the proportions of each epithelial cell type in the WT and BRICHOS lungs. (**I**) Dot plot showing UCell scores for selected gene sets for each cell type. The results for WT and BRICHOS lungs are combined by cell type. (**J**) UMAP of the mesenchymal cells from mouse lungs at day 42. (**K**) Proportions of mesenchymal cell types in the WT and BRICHOS mouse lungs at day 42. (**L**) Dot plot showing the UCell scores for selected gene sets separated by mesenchymal cell type.

We next examined shifts in gene expression within each cell compartment. Gene set enrichment analysis between Bleo and PBS treatment identified the alveolar epithelial and mesenchymal compartments to have the most upregulated gene set enrichment changes (**Figure 1E**). In the Bleo model, the alveolar epithelium was enriched in the ISR gene signature—derived from Clustering by Inferred Co-Expression (CLIC)(28, 37)—as well as epithelial-to-mesenchymal transition (EMT), P53, coagulation, apoptosis, and multiple inflammatory signaling pathways including interferon-alpha/gamma responses and TNFA signaling via NFKb. The Bleo mesenchyme was also enriched in EMT, Mtorc1, complement, and inflammatory signaling pathways. A parallel analysis of compartments in the BRICHOS model showed some overlapping patterns with Bleo; EMT, Mtorc1, and inflammatory gene sets were enriched in the mesenchyme, and the alveolar epithelial compartment had enrichment in the ISR, EMT, P53, apoptosis, and inflammatory gene sets seen in Bleo (**Figure 1J**). However, unlike the Bleo model, both the BRICHOS mesenchyme and alveolar epithelium were enriched in gene sets involved in cell proliferation (*i.e.* DNA repair, G2M checkpoint), oxidative phosphorylation and reactive oxygen species (ROS). This divergent pattern of increased cell proliferation only in the BRICHOS model likely represents differences in the continuous vs. single insult nature of the models or the specific time points chosen for each model.

In the lymphoid and myeloid compartments, we observed relatively fewer gene set enrichment changes, especially in the Bleo model (**Figure 1E, J**). At the cell composition level, we found differences in cell composition within the immune compartments between the two models (**Supplemental Figure 3A-C, Supplemental Figure 4A-C**). In the Bleo model, perhaps owing to the differences in approach (isolation of nuclei from snap frozen tissue vs. creation of single cell suspensions followed by sorting to achieve representation across each cellular compartment), we did not identify granulocytes. In contrast, the BRICHOS model had an expansion of neutrophils in BRICHOS compared to the WT lung. In the Bleo model we found a decrease, to a near absence, in the relative frequency of alveolar macrophages and the emergence of an injury-associated macrophage population defined by expression of *Chil3* and *Ear2*, and enriched in TGF-β signaling and EMT (**Supplemental Figure 1F and 3B, C**). We did not find this population in the BRICHOS model, perhaps reflective of the different initiating stimuli of alveolar dysfunction (exogenous injury in Bleo versus continuous intrinsic AT2 stress in BRICHOS). We saw a population of macrophages defined by expression of *Arg1* and *Spp1* (Arg1 positive macrophages), which were enriched in EMT and inflammatory response genes in both models and oxidative phosphorylation in the Bleo model.(38) In contrast to the myeloid cells, lymphoid cell proportions were largely consistent in both models compared to their controls. Within the alveolar endothelium, we identified aCaps and gCaps(39) but saw minimal shifts in cell population frequencies between the fibrotic models and their controls (**Supplemental Figure 3D, E, Supplemental Figure 4D, E**). In summary, the analysis of the transcriptomic alterations within the lungs of Bleo and BRICHOS revealed convergent mechanisms, notably the emergence of an ISR-high, aberrant alveolar epithelium and an inflammatory and pro-fibrotic mesenchyme and myeloid compartment. Our data revealed divergent patterns as well, particularly differences within the immune compartment likely due to a combination of technical, timing and model-specific inherent differences.

**Figure 3:**
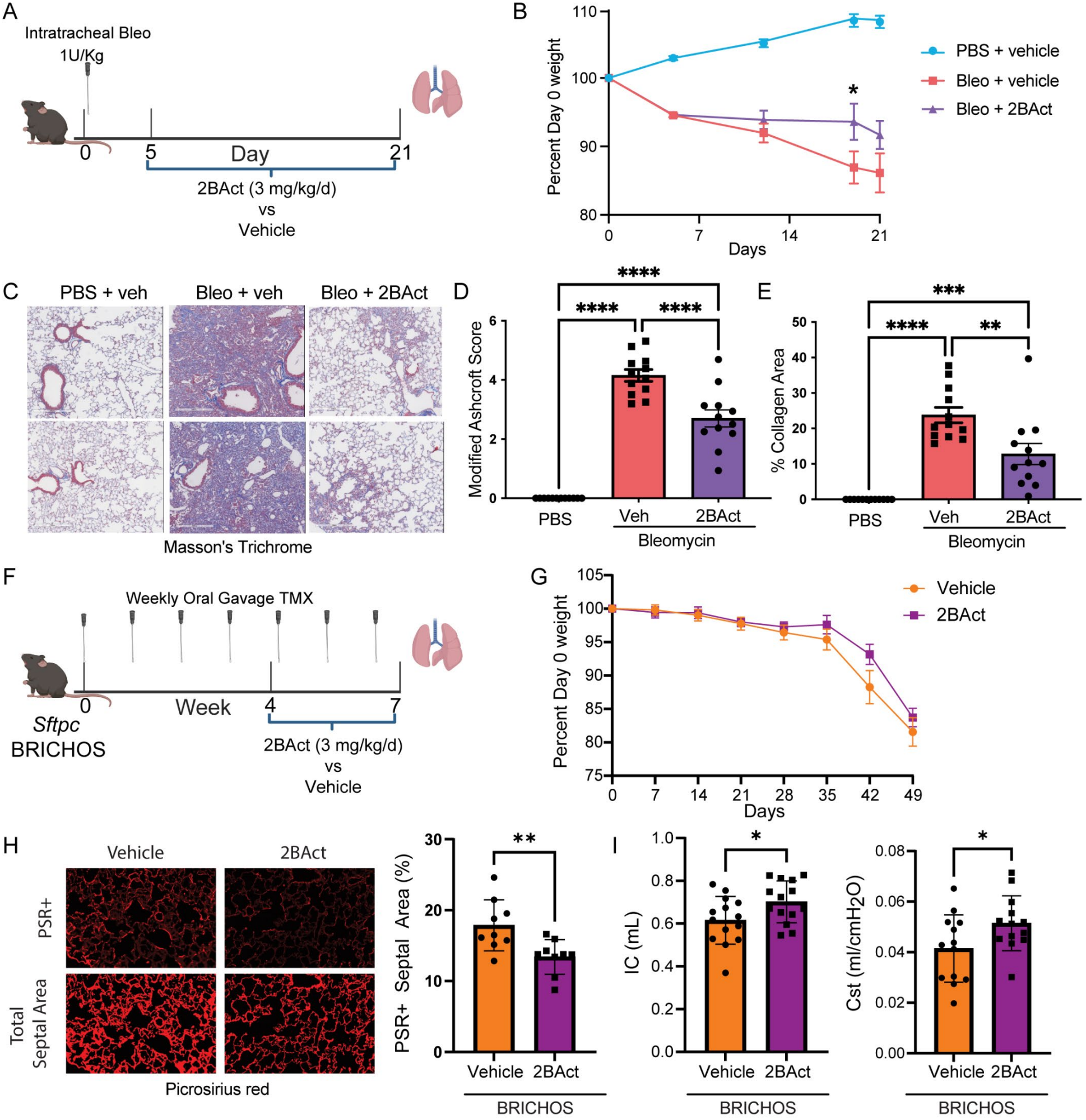
Pharmacological inhibition of the integrated stress response with 2BAct attenuates lung fibrosis and preserves pulmonary function *in vivo*. (**A**) Schematic of the bleomycin study design testing the impact of 2BAct. (**B**) Percent change in mouse bodyweights starting at the day of intratracheal PBS or bleomycin instillation (n= 17). Mann-Whitney test was performed comparing Bleo + vehicle to Bleo + 2BAct (* = p < 0.05). (**C**) Representative images of trichrome staining of agarose inflated mouse lungs on day 21 after PBS or bleomycin with vehicle or 3 mg/kg/day 2BAct. (**D**) Modified Ashcroft scores at day 21 after PBS or Bleo (n = 12). Each point is the average of 4 regions each in the left, cranial, middle and caudal lobes. (**E**) Percent collagen area (Masson’s trichrome staining) at day 21 (n = 12). (**F**) Schematic of the BRICHOS model 2BAct efficacy study design. (**G**) Percent change in mouse body weights compared to day 0 for the BRICHOS mouse treated with 2BAct or vehicle starting at week 4 (n = 18). (**H**) Representative images and quantification of picrosirius red stained BRICHOS lungs from mice treated with vehicle or 3mpk 2BAct (n=9). (**I**) Inspiratory capacity (IC, left) and static lung compliance (Cst, right) at day 42 of BRICHOS mice treated with vehicle or 3mpk 2BAct (n = 14). P-values calculated with one-way ANOVA (panels D, E) and two-tailed student t-test (panels H, I). p > 0.05, * p <= 0.05, ** p <= 0.01, *** p <= 0.001, **** p <= 0.0001.

### The alveolar epithelium in preclinical murine pulmonary fibrosis models contains an ISR enriched cell state

We identified that a subset of lung epithelia in both preclinical fibrosis models were enriched in the EMT and ISR gene sets (**Figure 1C, D, H, I**). To further characterize this, we isolated and re-clustered the epithelium and mesenchyme from each model. In the comparison of Bleo to PBS, we found that in the PBS controls cells clustered into AT2 and AT1 cells, whereas in the Bleo model there were fewer cells clustering into these homeostatic cell states, with the majority clustering into an activated AT2 cell state and a Krt8+ cell state (**Figure 2A, B, Supplemental Figure 1B**). Consistent with other groups’ analysis of the Krt8+ AT2 cell state,(2–11) we found that these cells were enriched in EMT, NFKb signaling, the P53 pathways and TGF-β signaling (**Figure 2C**). These cells were also enriched in the ISR gene signature (**Figure 2C, Supplemental Figure 6A**). Within the mesenchymal compartment of the Bleo conditioned lungs we identified transitional/inflammatory fibroblasts and *Runx1* expressing fibrotic fibroblasts not seen in the PBS lungs (**Figure 2D, E, Supplemental Figure 1C, 5B**).(40, 41) Gene set scoring showed that the fibrotic fibroblasts were enriched in TGF-β signaling, EMT, as well as other fibrosis associated signaling pathways (**Figure 2F**). Whereas the transitional/inflammatory fibroblasts were comparatively enriched in the ISR signature, the fibrotic fibroblasts were enriched in gene sets for the other arms of the UPR: IRE1 and ATF6.

Analysis of the BRICHOS model epithelia showed a similar segregation of the fibrotic BRICHOS and WT control alveolar epithelia with decreased AT1 cells in the BRICHOS model (**Figure 2G, H, Supplemental Figure 5C**). As expected, given the expression of the misfolded proSP-C that initiates the AT2 dysfunction in the model, the Krt8+ cells that appear specifically in the BRICHOS model and the BRICHOS AT2s, segregated from the WT AT2s. Krt8+ cells, and to a lesser extent the BRICHOS AT2 cells, were enriched in ISR and UPR signaling (**Figure 2I, Supplemental Figure 6B)**. The Krt8+ cells in the BRICHOS model were like the Bleo model AT2s in their enrichment in apoptosis and the P53 pathways. Within the mesenchymal compartment of the BRICHOS fibrotic lungs, like Bleo lungs, we identified transitional/inflammatory fibroblasts and the *Runx1* expressing fibrotic fibroblasts (**Figure 2J, K, Supplemental Figure 5D**). Gene set enrichment analysis showed that the BRICHOS fibrotic fibroblasts were similarly enriched in TGF-β signaling, EMT, as well as other fibrosis associated signaling pathways (**Figure 2L**). Similar to Bleo fibroblasts, the BRICHOS fibrotic fibroblasts were enriched in the IRE1 gene set.

Thus, analysis of the epithelial and mesenchymal compartments between these two models of lung fibrosis revealed overlap in the emergence of specific aberrant populations: Krt8+ alveolar epithelial cells and both transitional/inflammatory and fibrotic fibroblasts. Additionally, an enriched ISR within the alveolar epithelia was a shared finding in both models suggesting an area of convergence during fibrotic remodeling in two models initiated by very distinct alveolar epithelial stimuli.

### Inhibition of the ISR with 2BAct reduces fibrotic readouts in both murine preclinical models

Based on the overlap in an ISR active epithelium during fibrotic remodeling in each preclinical model, we next tested the impact of ISR inhibition using 2BAct. To establish an *in vivo* dose to use in the Bleo and BRICHOS fibrosis models we measured plasma levels of 2BAct in WT mice at escalating 2BAct doses (0.03, 0.3 and 3mg/kg, n = 17 per dose) 2 hours after the last dose (**Supplemental Figure 7A**) and utilized the acute induction of BRICHOS AT2 cell dysfunction from intraperitoneal (IP) TMX to establish target engagement. We validated that 7 days following IP TMX there is a strong ISR signal in the BRICHOS expressing AT2 cells (**Supplemental Figure 7B, C**). Based on the plasma levels of 2BAct, we selected two doses, 1 and 3mg/kg/day to test in the acute BRICHOS expression model (**Supplemental Figure 7D**). We discovered that the higher 2BAct dosing had a greater impact on AT2 cell ATF4 and CHOP protein levels by Western blotting, decreased the ISR gene signature, and attenuated many of the BRICHOS AT2 cell dysfunction associated signaling pathways (**Supplemental Figure 7E-G**). Based on these analyses, we proceeded with a dose of 3mg/kg/day in the fibrosis models.

In the Bleo model we randomized mice (n = 34) to receive 2BAct (3mg/kg/day) or vehicle at 5 days following IT bleomycin (1U/Kg) (**Figure 3A**). 2BAct treatment partially attenuated the Bleo associated weight loss and improved the fibrotic tissue remodeling seen on trichrome stain as assessed by Ashcroft score and total collagen area in histology (**Figure 3B-E**). ISR inhibition did not impact the bronchoalveolar lavage fluid (BALF) cell number but did decrease the inflammatory area on histology (**Supplemental Figure 8A-C**). GDF15 has been used as both a biomarker of fibrotic remodeling(42) and ISR activation(43, 44). 2BAct decreased IT bleomycin-induced (0.5U/kg) GDF15 in the BALF (**Supplemental Figure 8D**).

In the BRICHOS model we randomized mice (n = 34) to receive 2BAct (3mg/kg/day) or vehicle during weeks 4-7 in the 42-day fibrosis model (**Figure 3F**). In this model, 2BAct did not have a statistically significant impact on weight loss (**Figure 3G**) but decreased septal collagen deposition by picrosirius red staining (**Figure 3H**), and resulted in improved lung physiology by measurement of inspiratory capacity (IC) and static lung compliance (Cst) by flexiVent measurement (**Figure 3I**). Thus, we show for the first time that ISR attenuation in an intrinsic model of disrupted AT2 proteostasis can reduce fibrosis and improve lung physiology. As in the Bleo model 2BAct did not impact BALF cell count and did not impact protein leak into the BALF (**Supplemental Figure 8E,F**), suggesting the improved physiology from 2BAct was not from decreased alveolitis or lung injury. Transcriptomic analysis of whole lung RNA from the chronic BRICHOS fibrosis model showed a global attenuation of the ISR with 2BAct as well as many of the fibrosis associated signaling pathways and, specifically, EMT (**Supplemental Figure 9**). Taken in whole, the *in vivo* experimentation with 2BAct in the two preclinical models of fibrosis demonstrated both successful target engagement of the ISR and a reduction of multiple metrics of fibrotic lung remodeling.

### ISR inhibition reshapes the fibrosing lung

Based on the improvement in fibrotic endpoints in our fibrosis modeling, we next asked how 2BAct impacted the transcriptional landscape in each preclinical model. SnRNAseq analysis of lungs at day 14 in the IT bleomycin model from vehicle and 2BAct treated mice (n=2 respectively) showed segregation of vehicle and 2BAct cells within each cellular compartment (**Figure 4A, B**). A similar analysis (scRNAseq) in the BRICHOS model at day 42 from vehicle/untreated and 2BAct treated mice (n=4 and 2 respectively) showed a more subtle shift in cell populations (**Figure 4C, D**). We next asked whether there were alterations in signaling pathways associated with the fibrosing lung between the two models. In both models, we found attenuation of the EMT gene set in several compartments in the 2BAct lungs, most notably within the lung mesenchyme (**Figure 4E-H**). In the Bleo model, ISR attenuation decreased TGF-β gene set expression in the mesenchyme.

**Figure 4:**
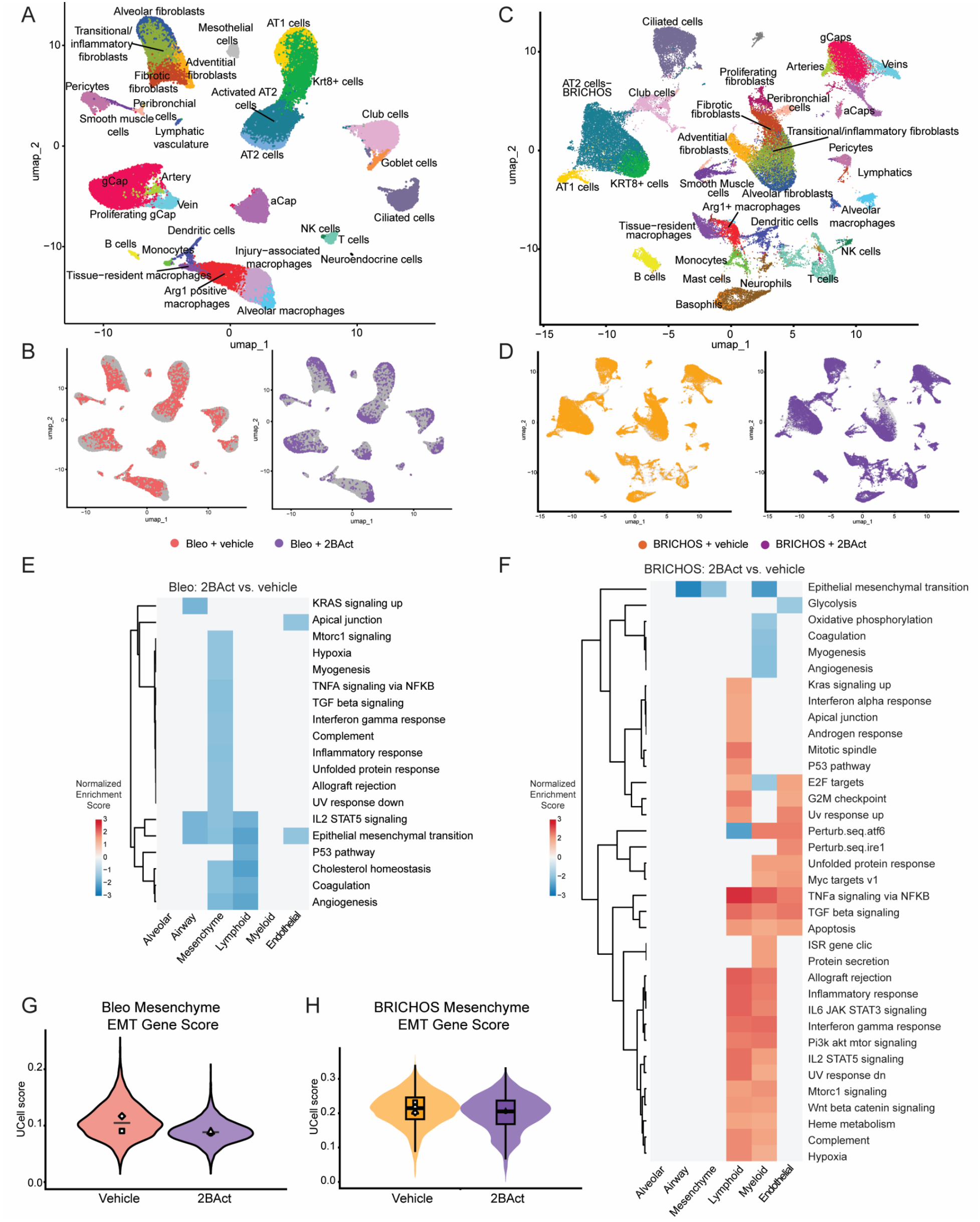
Pharmacological ISR modulation with 2BAct coordinates a multi-compartment reduction of fibrotic programs Bleo and BRICHOS mutant fibrotic lungs. **(A)** UMAPs of snRNA-seq of lung cells from mice 14 days after IT Bleomycin (Bleo) treated with vehicle (n=2) or 2BAct (n=2) colored by cell type and treatment (**B**). **(C)** UMAPs of scRNA-seq of lung cells from BRICHOS mice treated with vehicle (n=4) or 2BAct (n=2) colored by cell type and treatment (**D**). (**E**) Heatmap by cell compartment of normalized enrichment scores comparing 2BAct and vehicle treated Bleo mice and (**F**) 2BAct and vehicle treated BRICHOS mice using GSEA and the Hallmarks gene sets. Only significant results are shown (adjusted p-value < 0.05). (**G**) Violin plot of the mesenchyme compartment in vehicle and 2BAct treated Bleo mice showing median and individual replicate expression of the EMT gene score calculated by UCell. (**H**) Violin plot of the mesenchyme compartment in vehicle and 2BAct treated BRICHOS mice showing median and individual replicate expression of the EMT gene score calculated by UCell.

To better understand the ways in which different cell types responded to ISR attenuation, we next isolated each compartment for further analysis. Treatment with 2BAct increased the proportion of AT1 cells in both models (**Figure 5A, B and E, F, Supplemental Figure 10A, C**) suggesting either a reduction in AT1 cell loss or increased AT2 to AT1 differentiation when the ISR is attenuated. In the Bleo model, ISR inhibition also decreased the proportions of activated AT2 cells and Krt8+ cells, two populations of cells that greatly expanded in this model, and increased the proportion of normal AT2 cells. Consistent with a continuous insult in the BRICHOS model, the reduction in Krt8+ cells by 2BAct was more muted compared to the Bleo model.

**Figure 5:**
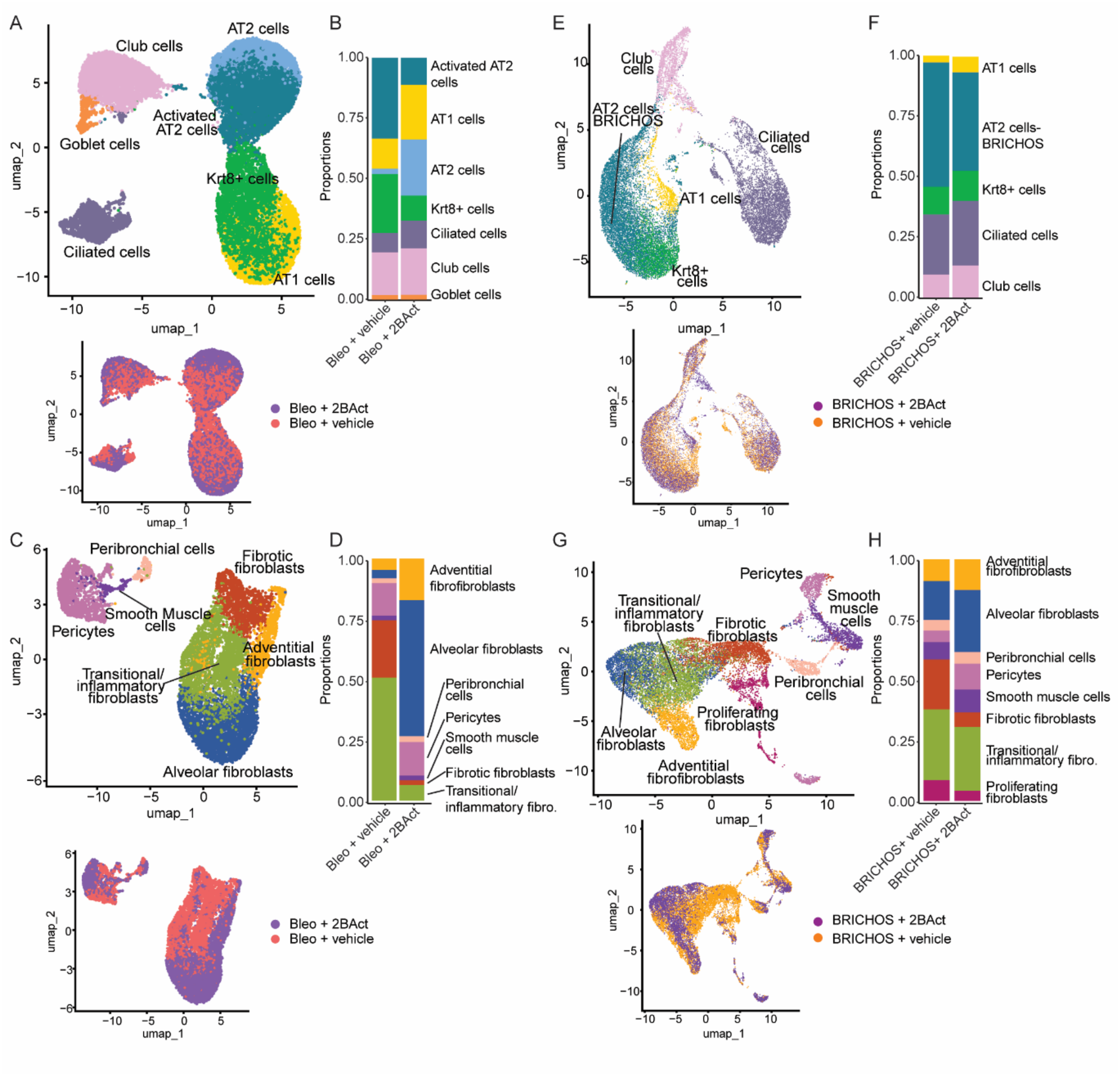
2BAct treatment attenuates the expansion and pro-fibrotic transcriptomic phenotypes of transitional epithelial and mesenchymal cell states. (**A**) UMAP of the epithelial cells from mouse lungs 14 days after IT bleomycin shows separation of nuclei transcriptomes by cell type (top) and vehicle (n=2) or 2BAct (n=2) treatment (bottom). (**B**) Stacked bar graphs showing the proportions of epithelial cell types in vehicle or 2BAct treated Bleo-injured lungs. (**C**) UMAP of the mesenchymal cells from mouse lungs 14 days after IT bleomycin shows separation of nuclei transcriptomes by cell type (top) and vehicle (n=2) or 2BAct (n=2) treatment (bottom). (**D**) Stacked bar graphs showing the proportions of mesenchymal cell type in vehicle or 2BAct treated Bleo-injured lungs. (**E**) UMAP of the epithelial cells from BRICHOS lungs shows separation of cell transcriptomes by cell type (top) and vehicle (n=4) or 2BAct (n=2) treatment (bottom). (**F**) Stacked bar graphs showing the proportions of epithelial cell type in vehicle or 2BAct treated BRICHOS lungs. (**G**) UMAP of the mesenchymal cells from BRICHOS lungs shows separation of cell transcriptomes by cell type (top) and vehicle (n=2) or 2BAct (n=2) treatment (bottom). (**H**) Stacked bar graphs showing the proportions of mesenchymal cell type in vehicle or 2BAct treated BRICHOS lungs.

In both models, ISR inhibition increased the proportion of alveolar fibroblasts and reduced the proportion of transitional/inflammatory and fibrotic fibroblasts, albeit to a greater extent in the Bleo model (**Figure 5C, D and G, H, Supplemental Figure 10B, D**). Adventitial fibroblasts, which were reduced by bleomycin compared to control (**Figure 2D, E**), were increased by 2BAct in this model. Consistent with minimal impacts to other mesenchymal cell types in both the Bleo and BRICHOS models, and the absence of ISR gene signature upregulation, the proportions of non-fibroblast cell types in the mesenchyme compartment were not impacted by ISR inhibition.

Within the immune myeloid compartment, the impact of 2BAct on cell composition in the Bleo model was quite notable, with an expansion of alveolar macrophages and decrease in the proportions of injury-associated and Arg1+ macrophages with 2BAct (**Supplemental Figure 11A-C**). In the BRICHOS model there was a much more limited change in cell type composition within the immune compartment (**Supplemental Figure 11D-F**) however, we note that the lymphoid and myeloid compartments have changed transcriptionally in response to 2BAct treatment (**Figure 4F**). As was expected given the minimal population shifts observed in both models for the lymphoid and endothelial cell populations, 2BAct treatment did not impact the proportions of these cell types (**Supplemental Figures 12**). Together, our results show that inhibiting the ISR prevents or reverses hallmarks of the fibrotic lung, particularly within the epithelial and mesenchymal compartments, in both the Bleo and BRICHOS models of pulmonary fibrosis.

### Pro-fibrotic epithelial and mesenchymal niche signaling is reduced by ISR inhibition

To better understand how cell-cell communication and contact are altered in the Bleo and BRICHOS models with and without 2BAct treatment, we deployed CellChat on the alveolar epithelial cells and fibroblasts. In both models, we observed changes in the strength of the cell-cell communications that were partially abrogated by treatment with 2BAct (**Supplemental Figures 13A, B and 14A, B**). Transitional/inflammatory and fibrotic fibroblasts were major sources of signals that were increased in the fibrosis models and decreased with 2BAct treatment. We next asked which specific cell-cell communication pathways are altered in pulmonary fibrosis and by ISR inhibition. To accomplish this, we calculated the activity of each signaling pathway between alveolar epithelial cells and fibroblasts in the Bleo and BRICHOS models. Consistent with the increases in the overall signaling strengths in both models, these results predicted that many more signaling pathways were newly active or had an increased activity in the Bleo and BRICHOS models. For example, SPP1/osteopontin predicted signaling was completely absent in the WT or control animals but emerged in the fibrotic models (**Supplemental Figures 13C, D, 14C, D**).

We next focused on pathways with increased signaling in each of the model during fibrosis that were reduced with 2BAct treatment (**Figure 6A, B**). Pathways that met these criteria in Bleo included signaling pathways known to be important in fibrosis (e.g. SPP1 [osteopontin], FN1, collagen, tenascin, IGF and BMP). Some of these pathways overlapped in the BRICHOS model (SPP1, FN1, BMP), and specifically SPP1 signaling was reduced by 2BAct in the BRICHOS models and was reduced to the point that it was undetectable in the 2BAct treated Bleo model (**Figure 6A, B, D and Supplemental Figures 13, 14, Supplemental Figure 15C**).However, there were distinct changes to signaling between the two models. For example, among the thrombospondin ECM glycoprotein signaling network, there was a shift away from Thbs3 signaling towards fibrosis-associated Thbs1 signaling that is reversed by 2BAct in the Bleo model but not impacted in the BRICHOS model (**Figure 6C, Supplemental Figure 15A**). Similarly, tenascin signaling was increased in Bleo and reversed by 2BAct in the Bleo model but not altered in the BRICHOS model (**Figure 6C, Supplemental Figure 15B**), whereas midkine (MK) signaling, a heparin-binding growth factor, was only identified in the BRICHOS model and inhibited with 2BAct (**Figure 6D, Supplemental Figure 15D**). Together, these data show that inhibiting the ISR reduced or eliminated many pathology-associated changes in intercellular communication in each preclinical model but did so by altering different signaling.

**Figure 6:**
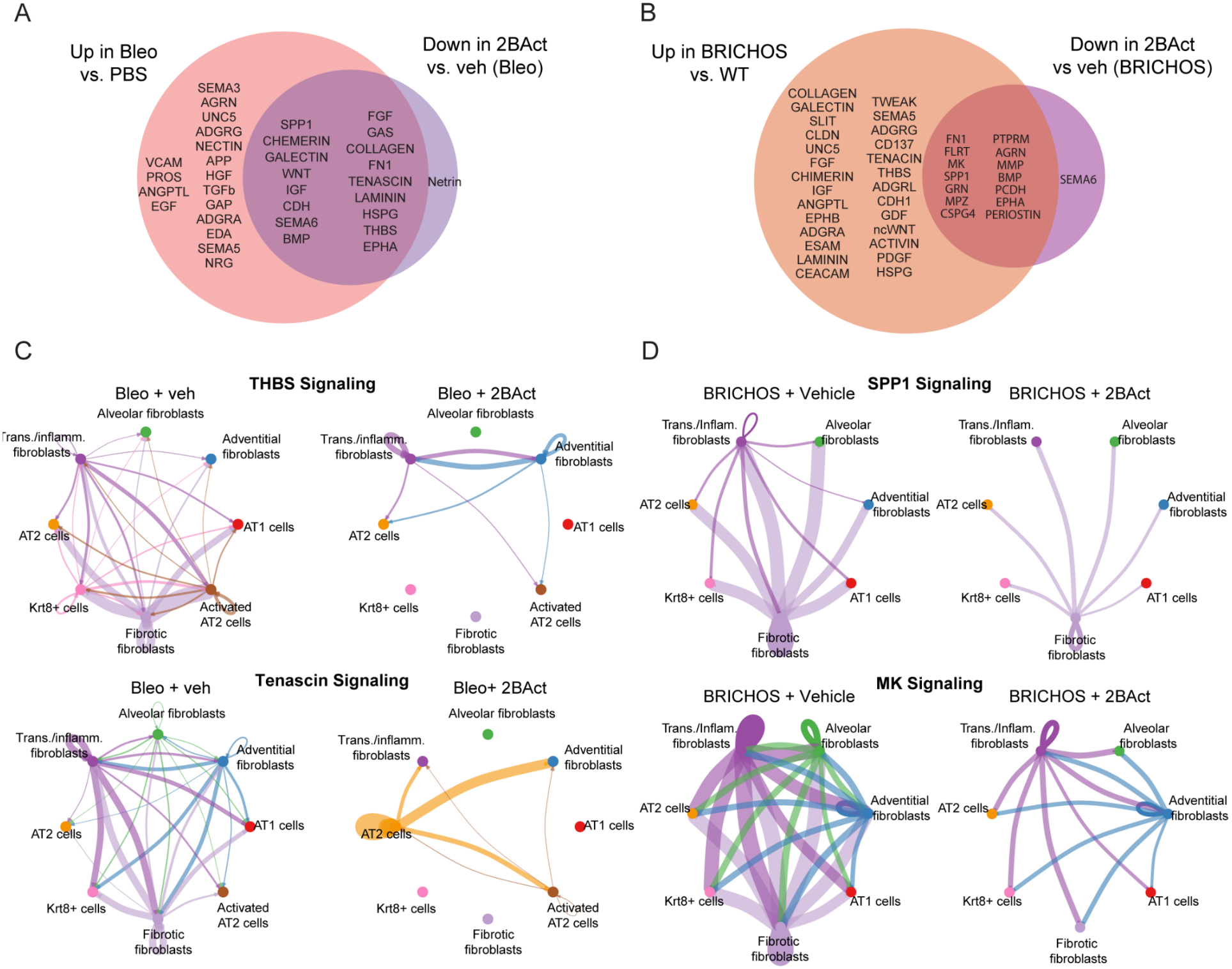
Computational inference of cell-cell communication networks in fibrotic models reveals alveolar niche rewiring following ISR inhibition. (**A**) Venn diagrams illustrating the intersection of signaling pathways identified by CellChat that are increased in Bleo versus PBS and decreased with 2BAct treatment and (**B**) increased in BRICHOS versus WT and decreased with 2BAct treatment. (**C**) Wire-diagram networks demonstrating specific directional communication pathways for THBS signaling (top) and Tenascin signaling (bottom) in the Bleo model comparing vehicle versus 2BAct treatment. (**D**) Wire-diagram networks demonstrating specific directional communication pathways for SPP1 signaling (top) and MK signaling (bottom) in the BRICHOS model comparing vehicle versus 2BAct treatment.

### An Active Integrated Stress Response Marks Aberrant Epithelial Cells in Human Pulmonary Fibrosis Lungs and Drives Alveolar Epithelial Reprogramming

To investigate whether an ISR active cell state exists in the lungs of patients with pulmonary fibrosis (PF) we interrogated the PF and normal lung single-cell RNA sequencing dataset deposited by Natri, *et al* (GSE227136), which contains one of the largest collections of PF donor single-cell transcriptomics data.(45) Within each cell compartment we identified segregation of cells from PF explants and those from normal donor lungs (**Supplemental Figure 16A, B**). We next analyzed the full lung dataset for expression of an Epithelial Mesenchymal Transition (EMT) gene set using the Molecular Signatures Database(46, 47) and an ISR gene signature derived from Clustering by Inferred Co-Expression (CLIC).(28, 37) We found an expected enrichment of EMT within the lung mesenchyme, but also a subset of lung epithelia enriched in the EMT and ISR gene sets (**Supplement al Figure 16C,D**).

Based on the detection of an elevated ISR signature in the epithelial compartment, we isolated the epithelia and re-clustered (**Figure 7A**). Within the alveolar cell compartment, we saw the segregation of alveolar epithelial cells from normal lung donors into AT2 and AT1 cell clusters, whereas the PF lung cells contained both KRT5-KRT17+ aberrant basaloid cells and transitional AT2s (**Figure 7B**). We next re-scored the EMT and ISR gene sets in the epithelium and identified that KRT5-KRT17+ aberrant basaloid cell are enriched in EMT compared to the other epithelial cell states (**Figure 7C, Supplemental Figure 16E**) and KRT5-KRT17+ aberrant basaloid cells and transitional AT2s are enriched in the ISR gene set compared to AT2s and AT1s (**Figure 7D, Supplemental Figure 16F**). This analysis identified an elevated ISR in aberrant alveolar epithelial cells states in the lungs of patients with PF.

**Figure 7:**
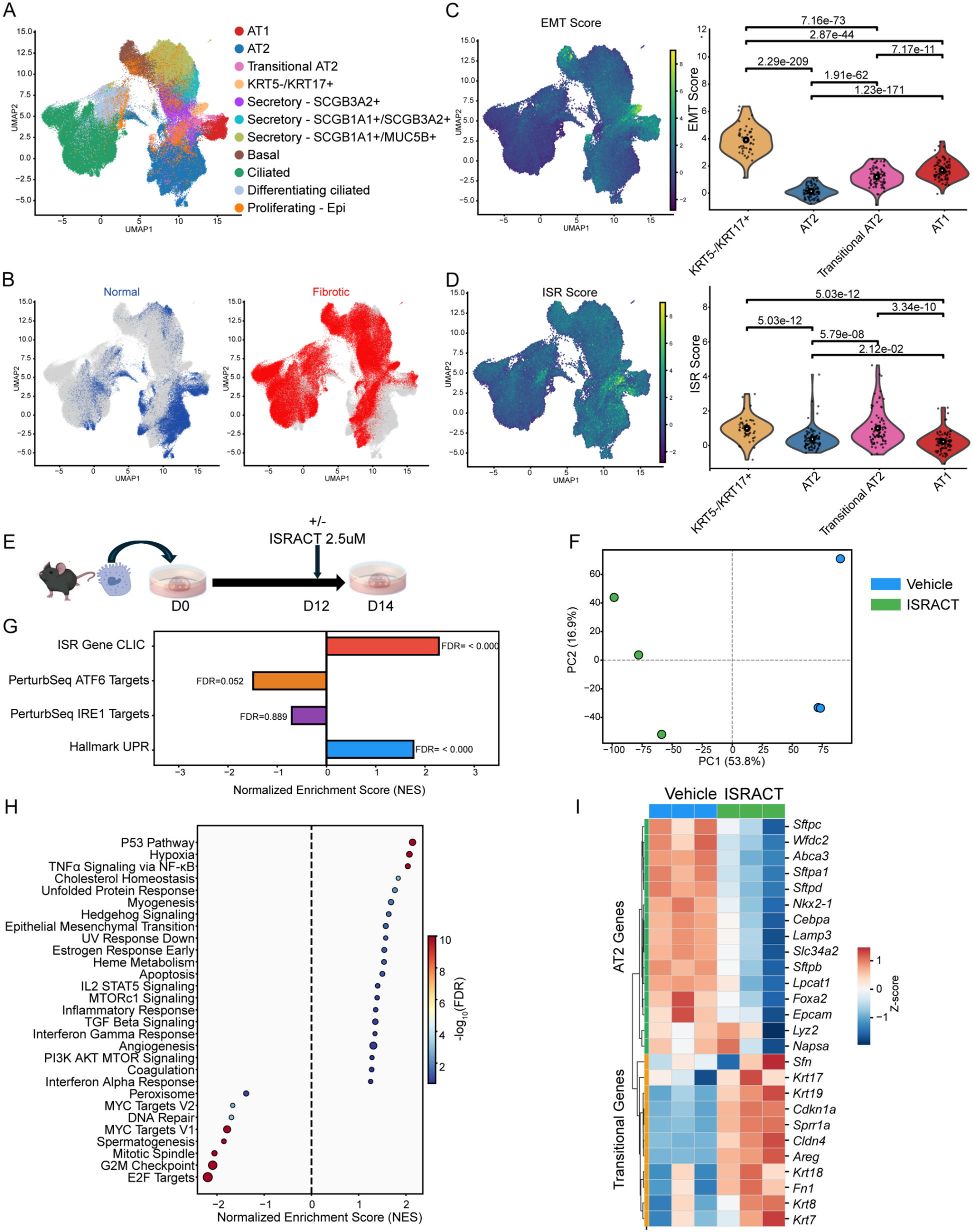
An active integrated stress response marks aberrant epithelial cells in fibrotic human lung and drives alveolar reprogramming. **(A)** Single-cell RNA sequencing of normal and fibrotic human lung epithelial cells (GSE227136) shows segregation by cell type (**B**) and reveals that aberrant epithelial populations — including Transitional AT2 and KRT5-/KRT17+ cells—are more abundant in fibrotic lungs. (**C, D**) Feature plot (left) and violin plot (right) of the subset of alveolar epithelial cells showing the UCell calculated EMT (C) and ISR (D) gene scores. UCell scores were averaged within each donor for each cell type, with each donor representing one biological replicate (solid black points). Mean scores across donors are shown with a hollow point and cell-type differences were assessed by Kruskal–Wallis test followed by two-sided pairwise Mann–Whitney U tests. P values were adjusted for multiple comparisons using the Benjamini–Hochberg method; adjusted P < 0.05 was considered significant. (**E**) Pharmacologic ISR activation (ISRACT-01, 2.5 µM) in mouse AT2 cells grown in alveolosphere culture from D12 to D14 drives broad transcriptional reprogramming as shown by PCA (**F**), and induces a strong ISR gene signature and Hallmark UPR enrichment by GSEA without activating other UPR branches (**G**). GSEA pathway analysis (**H**) reveals ISRACT activation of aberrant cell programs, and (**I**) downregulation of canonical AT2 identity genes with concomitant upregulation of transitional cell genes.

Based on identifying an active ISR in the aberrant alveolar epithelial cells in PF lungs, we next asked whether stimulation of the ISR in AT2 cells was sufficient to drive a cell state change. Mouse AT2s were isolated by FACS from *Sftpc-ERT2Cre;Rosa26-lsl-Tdtomato* mice 14 days after tamoxifen (TMX) induced AT2 Tdt+ expression and placed into AT2-only alveolosphere culture. To activate the ISR without activation of the parallel unfolded protein response arms, we used the recently described ISR activator ISRACT-01 which inhibits eIF2B through binding in the same pocket as ISRIB and other eIF2B activators(48). After 12 days of culture, AT2 alveolospheres were treated with ISRACT-01 (2.5uM) or vehicle for 48 hours and AT2s were collected for RNA sequencing (**Figure 7E**). Treatment with ISRACT-01 induced significant transcriptional changes (**Figure 7F**) with enrichment in the ISR (**Supplemental Figure 17**) without activation of the ATF6 or IRE1 branches of the UPR (**Figure 7G**). Gene set enrichment analysis revealed activation of pathways associated with shifts towards an aberrant epithelial cell state including P53 signaling and EMT and decreases in pathways associated with proliferation (**Figure 7H**). AT2 cell defining genes, including those associated with surfactant production and the transcription factors *Nkx2.1* and *Cebpa* were decreased in ISRACT treated AT2s and marker genes of the transitional Krt8+ cell state were increased **(Figure 7I**). Together, this analysis revealed that stimulation of the ISR in AT2s is sufficient to produce a cell autonomous loss of AT2 defining marker genes and activation of aberrant programs, including upregulation of EMT and inflammatory gene sets.

## Discussion

Idiopathic pulmonary fibrosis (IPF) and related progressive fibrotic lung diseases represent a major unmet medical need. Despite the approval of pirfenidone, nintedanib, and nerandomilast which slow disease progression, these agents do not halt or reverse fibrosis, and mortality remains high.(49–52) A central challenge in the field is identifying targetable molecular mechanisms across the heterogeneous spectrum of disease-initiating events and the common endpoint of irreversible fibrotic remodeling. Current evidence supports the hypothesis that repetitive alveolar epithelial injury and dysfunction drives fibrotic remodeling through paracrine activation of resident mesenchymal cells.(20) Here, we demonstrate that the ISR is active within aberrant alveolar epithelial cell states in human PF and in two mechanistically distinct murine models of lung fibrosis, and that pharmacological inhibition of the ISR with 2BAct attenuates fibrotic remodeling across both models. These findings establish the ISR as a convergent, therapeutically targetable pathway in pulmonary fibrosis driven by disparate initiating stimuli.

A central strength of this work is the interrogation of two preclinical fibrosis models initiated by fundamentally different stimuli: the intratracheal bleomycin model, in which exogenous genotoxic and oxidative injury drives acute alveolar damage and subsequent fibrotic remodeling,(53) and the SFTPC BRICHOS mutation model, in which intrinsic misfolding of proSP-C imposes chronic AT2 cell ER stress and proteostatic dysfunction, recapitulating familial interstitial lung disease associated with *SFTPC* mutations.(2, 15, 16) The contrasting disease mechanisms — extrinsic epithelial injury versus intrinsic epithelial stress — create a natural experimental framework for distinguishing pathway-specific from stimulus-specific responses.

Despite different initiating stimuli, both models shared several hallmark transcriptomic and cellular features. First, a Krt8⁺ transitional alveolar epithelial cell state enriched in p53, apoptotic and inflammatory gene signatures expanded in both fibrotic models. This population has been described across multiple injury and fibrosis models as an intermediate state in the AT2-to-AT1 differentiation trajectory.(2–11) Consistent with the human IPF data, Krt8⁺ cells in both murine models were enriched in the ISR signature. Second, both models gave rise to molecularly analogous fibroblast subpopulations: transitional/inflammatory fibroblasts and Runx1-expressing fibrotic fibroblasts.(40, 41) Fibrotic fibroblasts in both models were enriched in TGF-β signaling and EMT gene sets, consistent with a myofibroblast-like, extracellular matrix-producing phenotype. Interestingly, the ISR and UPR genes signatures were enriched in transitional/inflammatory and fibrotic fibroblasts in both models suggesting a role for stress response pathways in pathology associated fibroblasts in both models.

The two models differed most strikingly in their immune responses. Bleomycin induced near-complete depletion of resident alveolar macrophages and the emergence of a Chil3/Ear2-expressing injury-associated macrophage population enriched in TGF-β and EMT signaling — a population consistent with the transitional, pro-fibrotic macrophage phenotype. These injury-associated macrophages were absent in the BRICHOS model. Both models shared a population of Arg1⁺/Spp1⁺ macrophages, consistent with the proliferating SPP1/MERTK-expressing macrophage population described in human IPF and implicated in ECM remodeling and fibrosis progression.(38, 54) The shared presence of SPP1⁺ macrophages across models with disparate initiating stimuli, alongside their well-characterized enrichment in human IPF, underscores the importance of this macrophage state as a common pro-fibrotic biomarker. The BRICHOS model also showed expansion of neutrophils not observed in the bleomycin dataset, though technical differences in sequencing approach (snRNAseq versus scRNAseq) preclude definitive conclusions about granulocyte representation across models.

Having established that the ISR is active in aberrant alveolar epithelial cell states in both human PF and preclinical models, we tested the antifibrotic potential of ISR inhibition using 2BAct, a small molecule that stabilizes the eIF2B decamer, desensitizes cells to phosphorylated eIF2α, restores protein synthesis and attenuates the transcriptional program.(28) The ISR is activated by four upstream kinases (PERK, GCN2, HRI, and PKR) that converge on phosphorylation of eIF2α in response to diverse cellular stressors. By targeting the common effector node downstream of all four kinases, 2BAct and other eIF2B activators attenuate ISR-driven cellular changes and gene expression regardless of the upstream initiating stress — a property well-suited to the heterogeneous etiology of pulmonary fibrosis. In both the bleomycin and BRICHOS fibrosis models, 2BAct treatment reduced histological, physiological, and transcriptional metrics of fibrotic remodeling. ISRIB, the first eIF2B activator discovered,(27) has also been shown to be efficacious in both exogenous injury and intrinsic stress models of pulmonary fibrosis.(32–34) The consistent efficacy of eIF2B activators across these mechanistically distinct models provides particularly strong evidence that ISR inhibition engages a shared fibrotic mechanism rather than a model-specific one.

In the alveolar epithelium, 2BAct increased the proportion of AT1 cells in both models, suggesting either reduced AT1 cell loss or enhanced progression through the Krt8⁺ transitional state toward AT1 fate. Consistently, 2BAct reduced the proportions of Krt8⁺ and activated AT2 cells, partially restoring the homeostatic alveolar epithelial composition. The reduction in Krt8⁺ cells was more pronounced in the bleomycin model than in the BRICHOS model, where the continuous presence of the misfolded protein sustains epithelial stress and limits the degree of normalization achievable by 2BAct. In the mesenchyme, 2BAct shifted fibroblast composition toward alveolar and adventitial fibroblast populations at the expense of transitional/inflammatory and fibrotic fibroblasts, with a greater magnitude of effect in the bleomycin model. EMT gene expression was reduced in fibroblast populations across both models, consistent with the global attenuation of EMT signaling observed at the compartment level. The myeloid compartment response to 2BAct differed between models in ways that mirrored their divergent immune profiles. In the bleomycin model, 2BAct expanded alveolar macrophages and reduced injury-associated and Arg1⁺ macrophage proportions, consistent with a reduction in the inflammatory and fibrotic monocyte-derived macrophage states that characterize acute bleomycin injury.(32) In the BRICHOS model, immune compartment composition was largely unchanged by 2BAct.

A key mechanistic question raised by these results is which specific populations of cells are directly versus indirectly impacted by ISR attenuation. Given their increased expression of the ISR gene set in both mouse models and in human IPF, aberrant alveolar epithelial cells are very likely a direct target of 2BAct. Indeed, *in vitro* experiments using purified AT2 cells have shown that ISR attenuation with ISRIB reduces the hypertrophic and polyploid phenotypes observed in fibrotic mouse models,(9, 35) and here we show that stimulation of the ISR in AT2 cells provokes a cell autonomous transitional cell-state change *in vitro*. To better understand the possible indirect impacts of ISR inhibition, we used CellChat to predict cell-cell communication in both models. Fibrotic fibroblasts and Krt8⁺ cells emerged as major hubs of pro-fibrotic intercellular signaling in both models, and these signals were attenuated by ISR inhibition. The pathways most consistently upregulated in fibrosis and downregulated by 2BAct — SPP1/osteopontin,(55) galectin,(56) collagen, and tenascin signaling(57) — represent established drivers of fibrotic remodeling. The specific molecular mechanisms by which the ISR promotes fibrotic remodeling and whether these effects are cell autonomous vs. non-autonomous roles will be important areas for future investigation.

The temporal dynamics of the impacts of the ISR on the development of fibrosis and relatedly, whether there is a therapeutic window in which ISR attenuation can prevent or reverse the development of fibrosis remain open questions. Here, we have focused on a single time point at a late stage in both fibrotic models. Thus, our data represent the integrated impact of ISR inhibition across multiple weeks of treatment. In the bleomycin model, the Krt8+ aberrant alveolar epithelial cells peak in abundance at approximately 10 days post-injury.(7) Initiating daily 2BAct administration at day 5, before these pathological cells reach their highest abundance and before fibrotic remodeling, raises the possibility that intervening before these cells emerge or while they are at their most abundant is critical for efficacy in mouse models. In patients, however, the IPF lung is highly heterogenous, with regions that are enriched for aberrant basaloid cells interspersed among highly fibrotic and normal tissue. For the BRICHOS model, we intervened with 2BAct at a later stage of fibrotic remodeling. It remains unknown whether the more modest reduction in fibrotic hallmarks in the BRICHOS model is due to differences in the relative timing of ISR inhibition during the development or inherent differences between a single extrinsic injury versus consistent proteostatic stress.

In summary, this work establishes the ISR as a defining feature of aberrant alveolar epithelial cell states in human PF, demonstrates its functional relevance across two mechanistically distinct preclinical models, and provides proof-of-concept that pharmacological ISR inhibition with 2BAct attenuates fibrotic remodeling while reshaping the transcriptional and intercellular signaling landscape of the fibrotic lung.

## Methods

### Sex as a biological variable

Both male and female mice were examined, and findings were similar unless otherwise noted.

### In vivo modelling

#### BRICHOS Model

Both male and female animals (aged 12-16 weeks) were utilized in all protocols. Mice were housed in an AALAC approved barrier facility at the University of Pennsylvania Perelman School of Medicine, and under Institutional Animal Care and Use Committee (IACUC) approved protocols (Protocol 807399). Generation of mice and TMX induced mutation expression was performed as previously described and detailed in the supplemental methods.

#### Bleomycin Model

C57BL/6 male mice ages 8-15 weeks were used for all bleomycin experiment. Mice were randomized by weight for each study arm. Prior to administering bleomycin, mice were anesthetized with ketamine and xylazine. 50uL of 0.5 U/kg or 1 U/kg bleomycin (MedChemExpress) or an equivalent volume of sterile PBS was instilled intratracheally using a 20G catheter. Anesthetized mice were monitored during recovery prior to returning to their cages. Starting at day 5, mice received 3mg/kg 2BAct (10mL/kg) or an equivalent volume of vehicle by oral gavage daily. At day 14 and day 21 after bleomycin, the mice were euthanized and used to measure fibrotic and transcriptional readouts as described below.

Analysis of fibrotic outcomes for each models is described in the supplemental methods.

### Transcriptomic analysis

#### Human dataset analysis

FASTQ files were downloaded from the Sequence Read Archive (SRA) for GSE227136, and was previously annotated with disease status and cell type. Our analysis was limited to what these authors previously defined as control and pulmonary fibrosis samples. Gene set analysis was performed using the AUCell module of SCENIC(58) using MSigDB Hallmark gene set collection(46) and ISR gene CLIC set described previously.(28)

#### Mouse dataset generation and analysis

See supplemental methods for sample generation from tissue. For the BRICHSO model, single-cell barcoded droplets were produced using 10X Single Cell 3′ v3 chemistry. Libraries generated were sequenced using the HiSeq Rapid SBS kit, and the resulting libraries were sequenced across the 2 lanes of an Illumina HiSeq2500 instrument in a high-output mode. To supplement the in-house dataset, four publicly available samples were obtained from the Gene Expression Omnibus (GEO; accession: GSE273122). The samples included two WT and two BRICHOS samples (SRX25475634, SRX25475635, SRX25475636, SRX25475637). Raw FASTQ files were downloaded from the Sequence Read Archive (SRA) and processed through the same pipeline described below. For the Bleo model, libraries were prepared using the Next GEM single cell 3’ kit v3.1 and sequenced on an Illumina NovaSeq6000 with the v1.5 chemistry sequencing kit.

See supplemental methods for alignment and ambient RNA correction, quality control and doublet detection, normalization, integration, and clustering, cell type annotation, single-cell gene set analysis, pseudobulk differential expression and gene set enrichment analysis, and ligand-receptor signaling analysis.

See supplemental methods for BRICHOS model AT2 and whole lung bulk RNA sequencing

### AT2 alveolosphere culture and ISR Stimulation

See supplemental methods for detailed protocol. AT2s were sorted from *Sftpc^CreERT2^*;*Rosa26^tdT^* mice treated with TMX and resuspended at GFR-Matrigel and cultured in AT2 maintenance media (see supplemental methods). On day 12 of culture, media was supplemented with 2.5uM ISRACT or vehicle. On day 14, AT2s were collected for RNA sequencing.

### Statistical Analysis

Values are shown as mean ± SD. GraphPad Prism was used to determine significance (P<0.05) by performing two-tailed t tests for comparison of two group means and one-way ANOVA for three or more group means. Statistical tests and tools for each analysis are explicitly described with the results or detailed in figure legends.

## Data and Code Availability

Code and transcriptomic datasets will be made available upon publication.

## Acknowledgements

We thank Astrid Gillich, Karin Lin, Katherine Labbe, and Lauren LeBon for their thoughtful and helpful recommendations to improve our manuscript. This study was supported by funding from the National Institutes of Health by grants 5R01HL176680 and 5R01HL172975 to JK, 1R01HL145408 to MFB, U.S. Department of Veterans Affairs (VA) Merit Review 2I01 BX001176 to MFB, and Perelman School of Medicine, University of Pennsylvania Dyson IPF Accelerator Fund to JK and MFB.

## SUPPLEMENTAL FIGURES

**Supplemental Figure 1:**
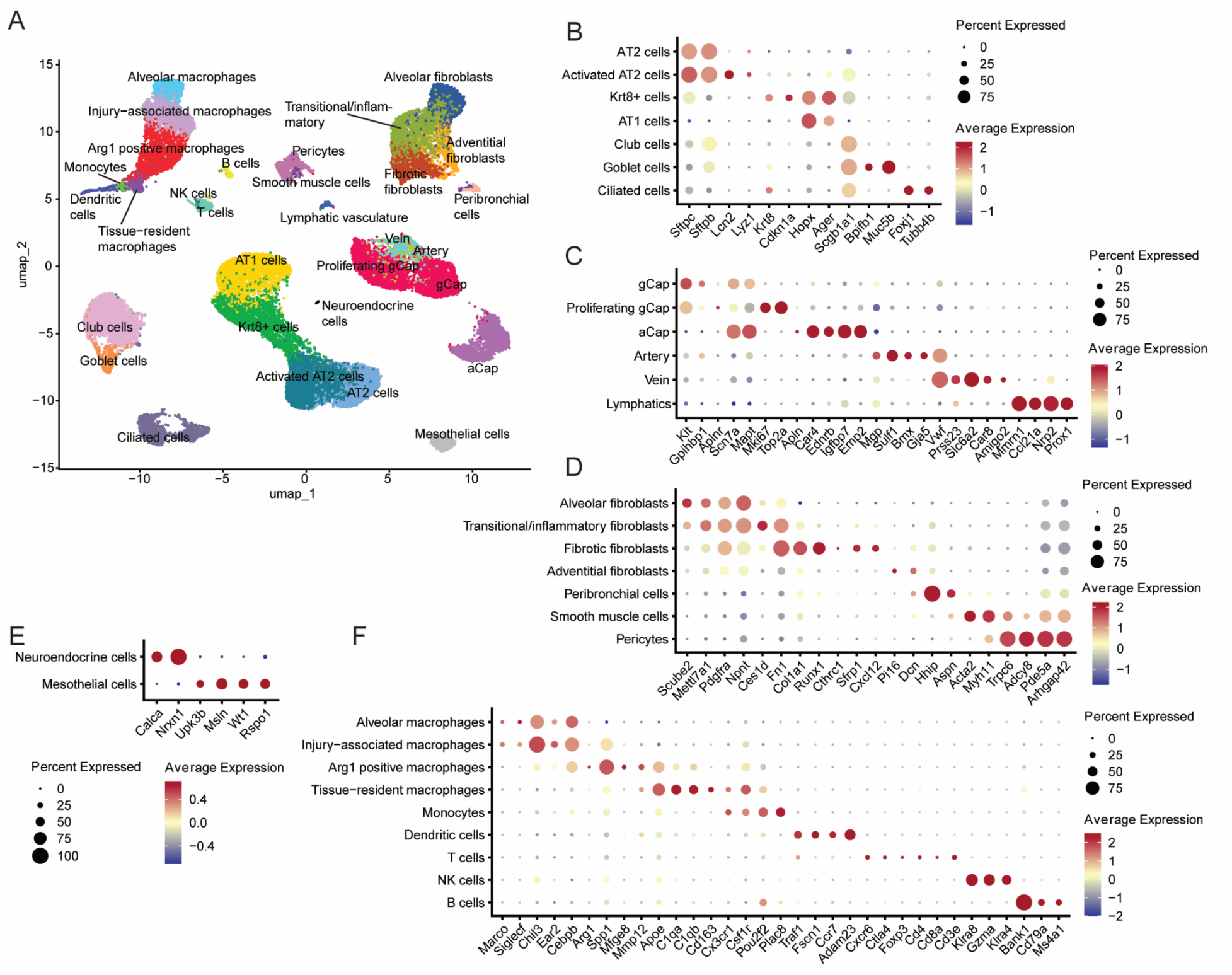
Marker gene expression for cell types in the Bleomycin model. (**A**) UMAPs of snRNA-seq of lung cells from mice 14 days after intratracheal instillation of 0.5U/kg bleomycin (Bleo) or PBS colored by cell type (**B-F**) Dot plots showing expression of key marker genes used for annotating the snRNA-seq data from the bleomycin model.

**Supplemental Figure 2:**
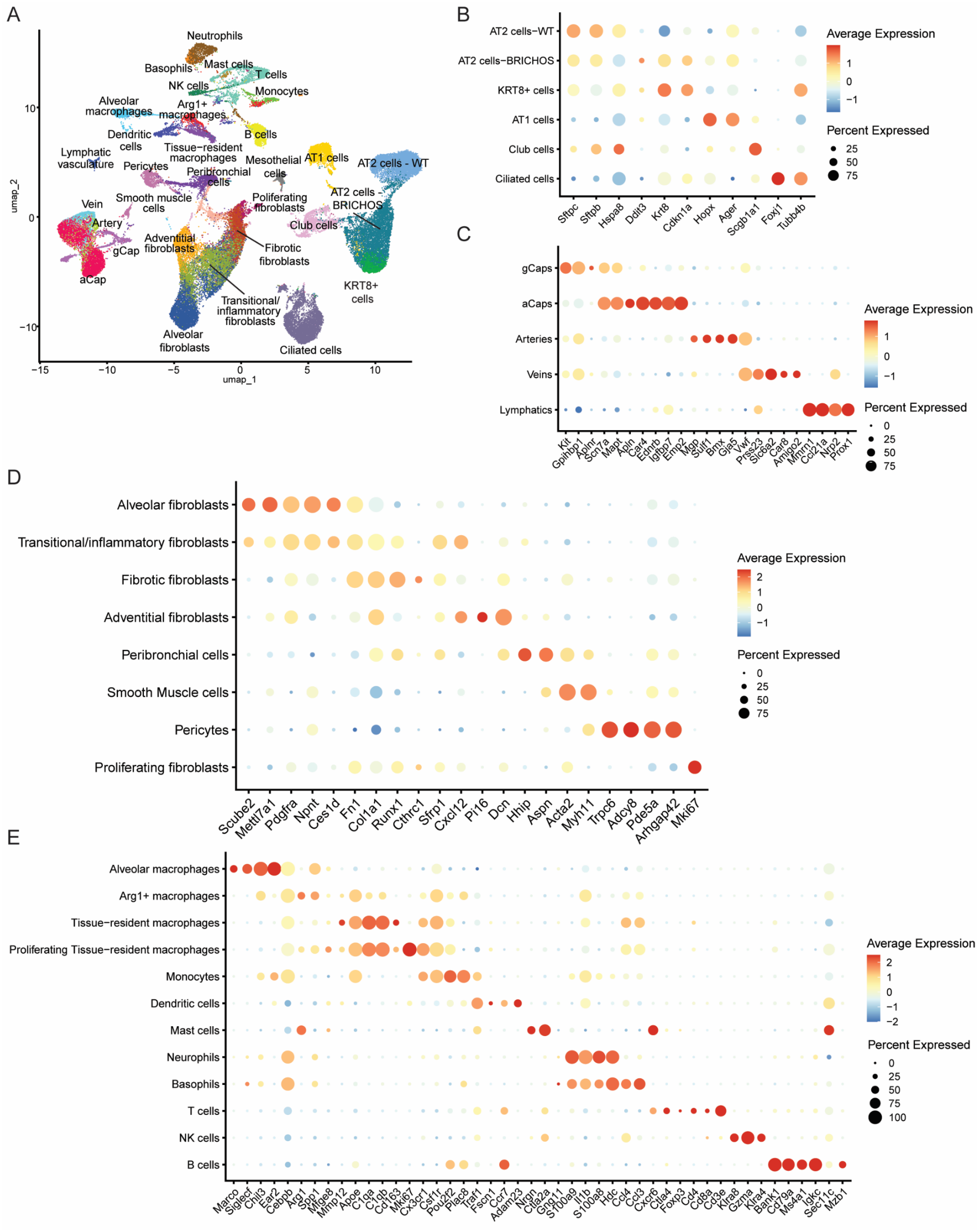
Marker gene expression for cell types in the BRICHOS model. (**A**) UMAPs of scRNA-seq of lung cells from WT and BRICHOS mice on day 42 after the start of weekly tamoxifen colored by cell type. (**B-E**) Dot plots showing expression of key marker genes used for annotating the snRNA-seq data from the BRICHOS model.

**Supplemental Figure 3:**
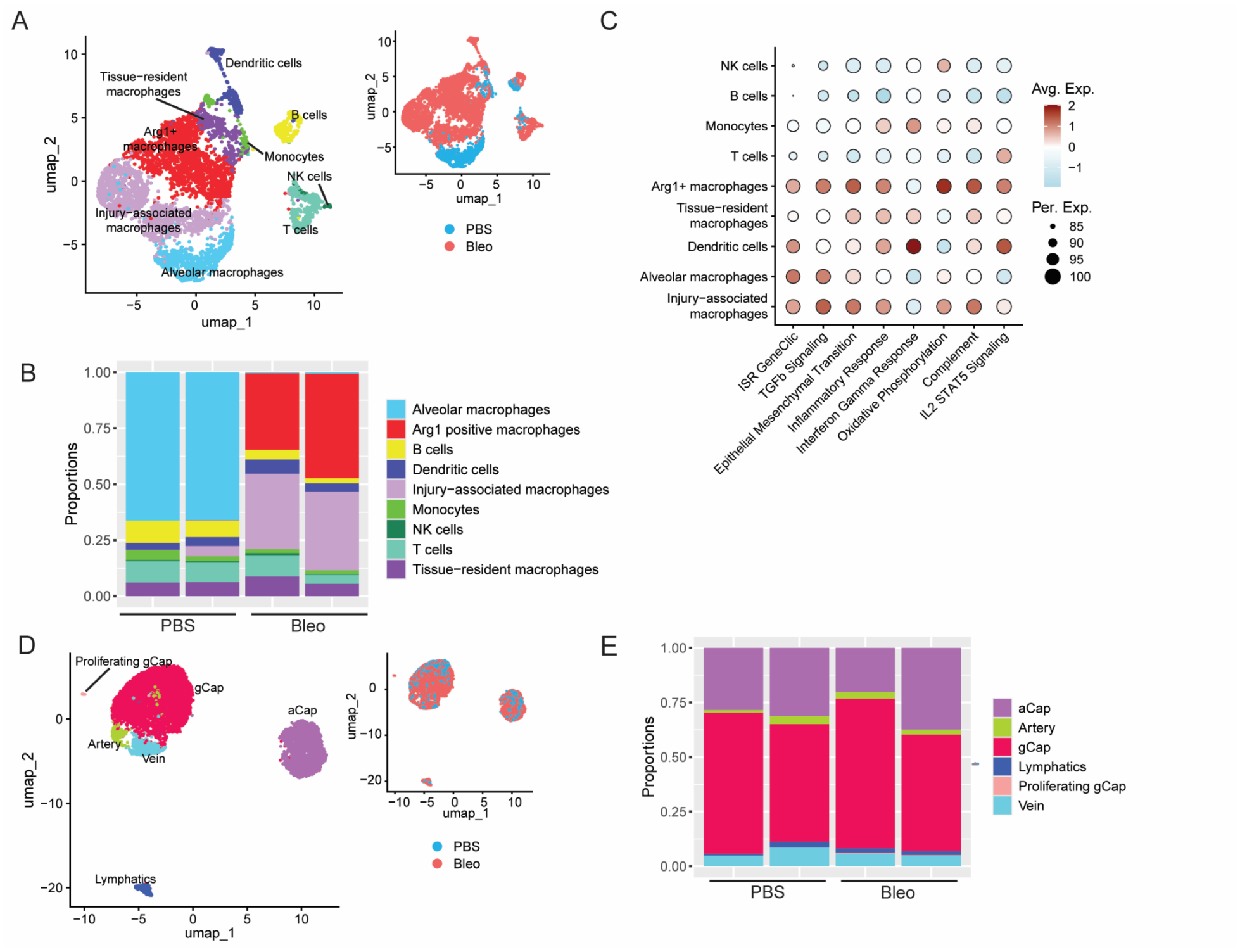
Alterations in immune and endothelial cell composition and transcriptomic states in Bleomycin model. (**A**) UMAP of the immune cells from mouse lungs (n = 2) 14 days after IT PBS or bleomycin shows separation of nuclei transcriptomes by cell type (left) and treatment (right). (**B**) Stacked bar graphs showing the proportions of each immune cell type in the PBS and bleo treated lungs. (**C**) Dot plot showing UCell scores for selected gene sets for each cell type. The results for PBS and bleo treated lungs are combined. (**D**) UMAP of the endothelial cells from mouse lungs 14 days after IT PBS or bleomycin. (**E**) Proportions of endothelial cell types in the PBS vs. bleo injured mouse lung.

**Supplemental Figure 4:**
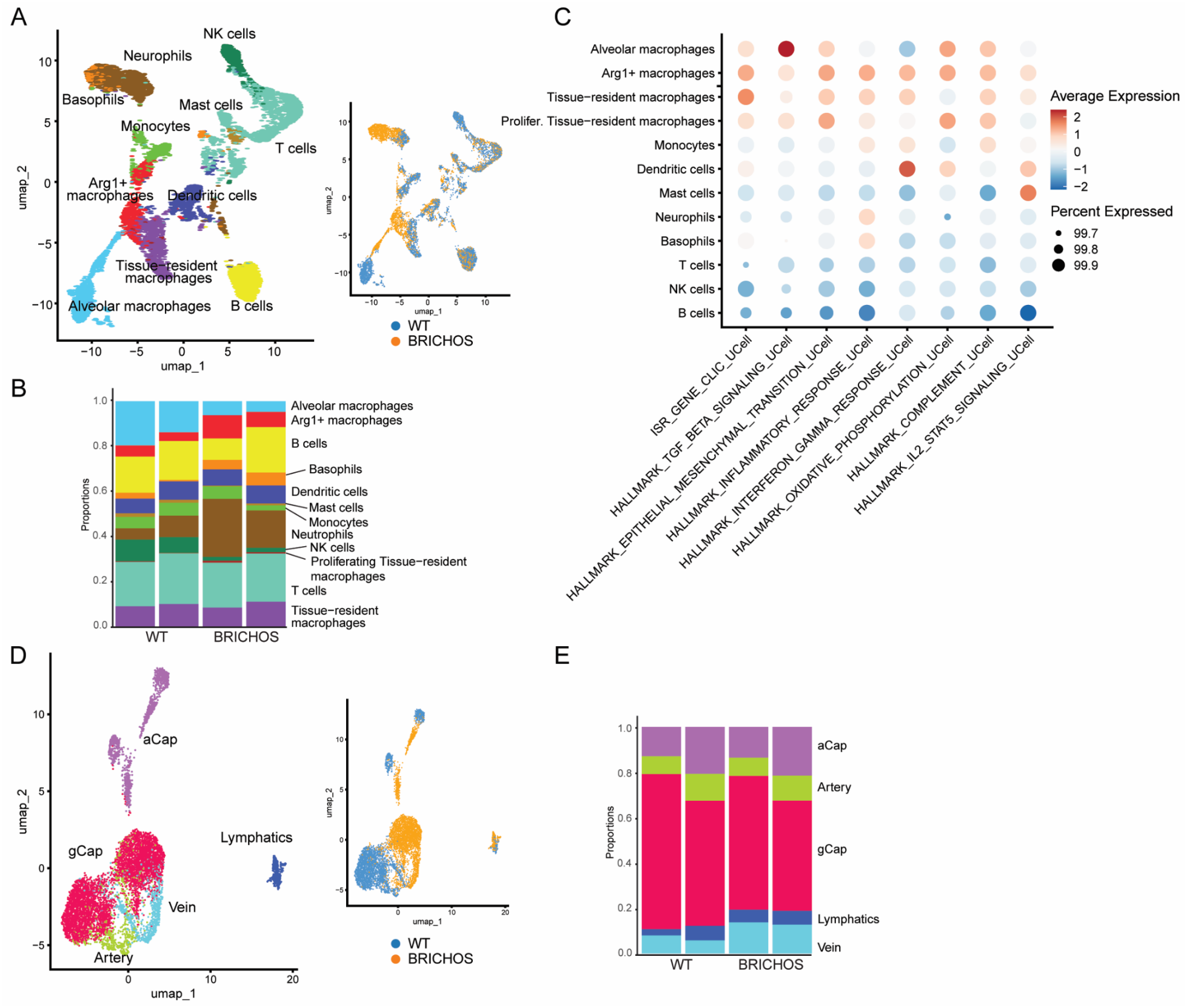
Alterations in immune and endothelial cell composition and transcriptomic states in BRICHOS model. (**A**) UMAP of the immune cells from WT or BRICHOS mouse lungs (n = 2) at day 42 shows separation of cellular transcriptomes by cell type (left) and treatment (right). (**B**) Stacked bar graphs showing the proportions of each immune cell type in the WT and BRICHOS lungs. (**C**) Dot plot showing UCell scores for selected gene sets for each cell type. The results for WT and BRICHOS lungs are combined. (**D**) UMAP of the endothelial cells from mouse lungs from WT or BRICHOS mice at day 42. Colors indicate cell type (left) and genotype (right). (**E**) Proportions of endothelial cell types in the WT and BRICHOS mouse lungs at day 42.

**Supplemental Figure 5:**
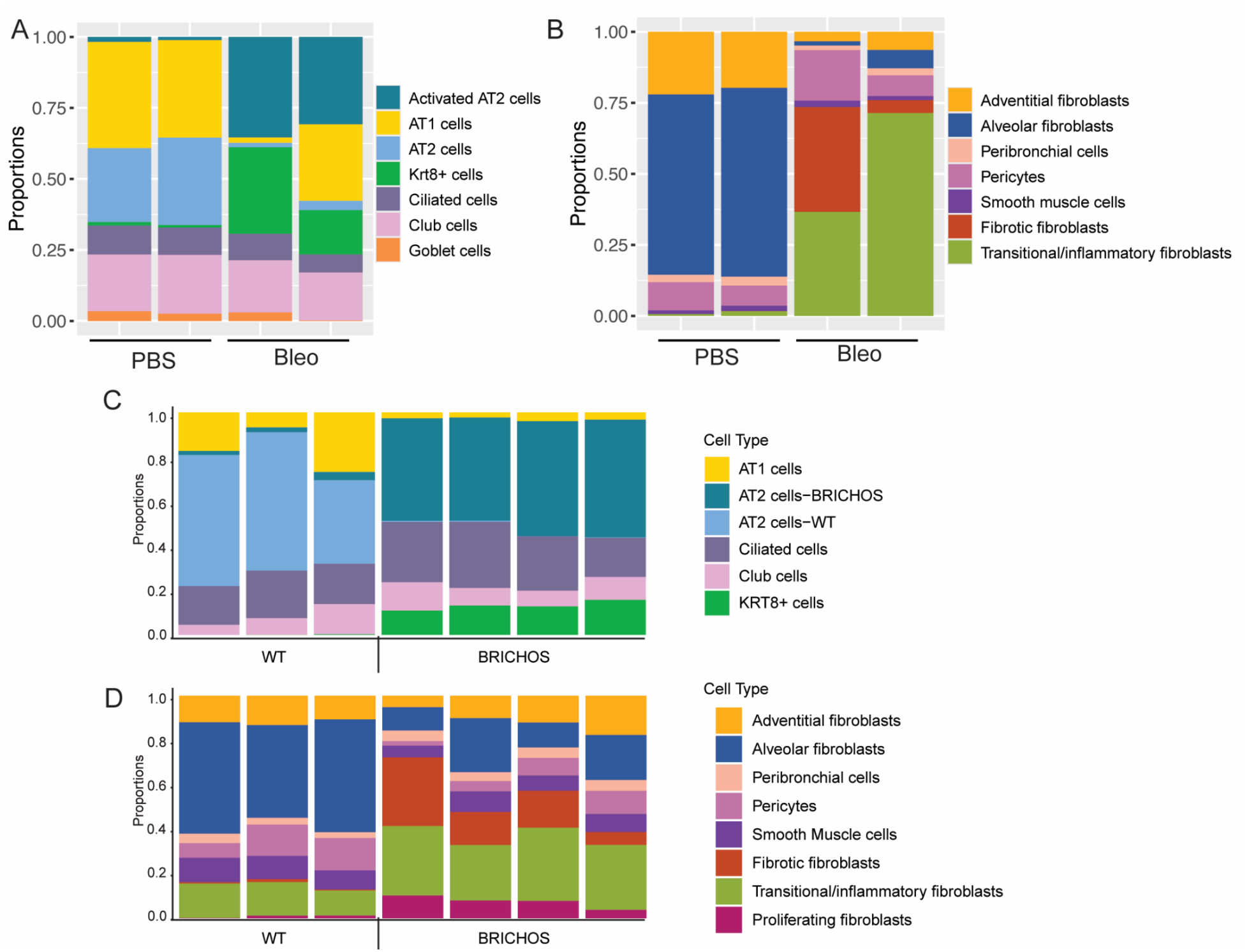
Biological replicates from Bleo and BRICHOS Epithelium and Mesenchyme. (**A**) Proportions of epithelial cell types and (**B**) mesenchymal cell types in the PBS vs. bleo injured mouse lung. (**C**) Proportions of epithelial cell types and (**D**) mesenchymal cell types in the WT and BRICHOS mouse lungs at day 42.

**Supplemental 6:**
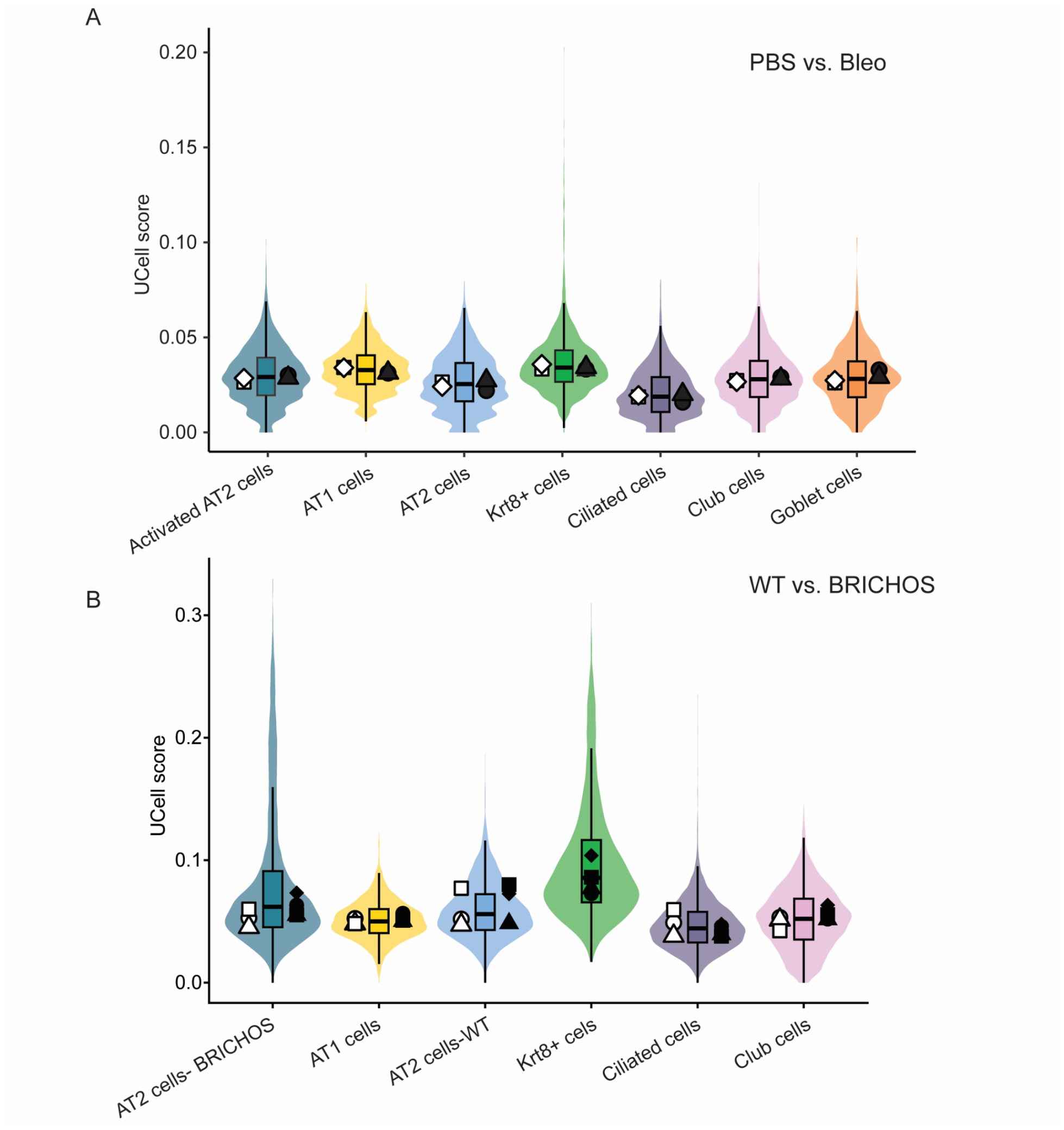
ISR expression in alveolar epithelial cell types. (**A**) Violin plots with median expression of ISR gene score by cell type in the Bleo model. Open shapes are individual replicate values from PBS treated mice and closed shapes are Bleo treated mice. (**B**) Violin plots with median expression of ISR gene score by cell type in the BRICHOS model. Open shapes are individual replicate values from WT mice and closed shapes are BRICHOS mice.

**Supplemental Figure 7:**
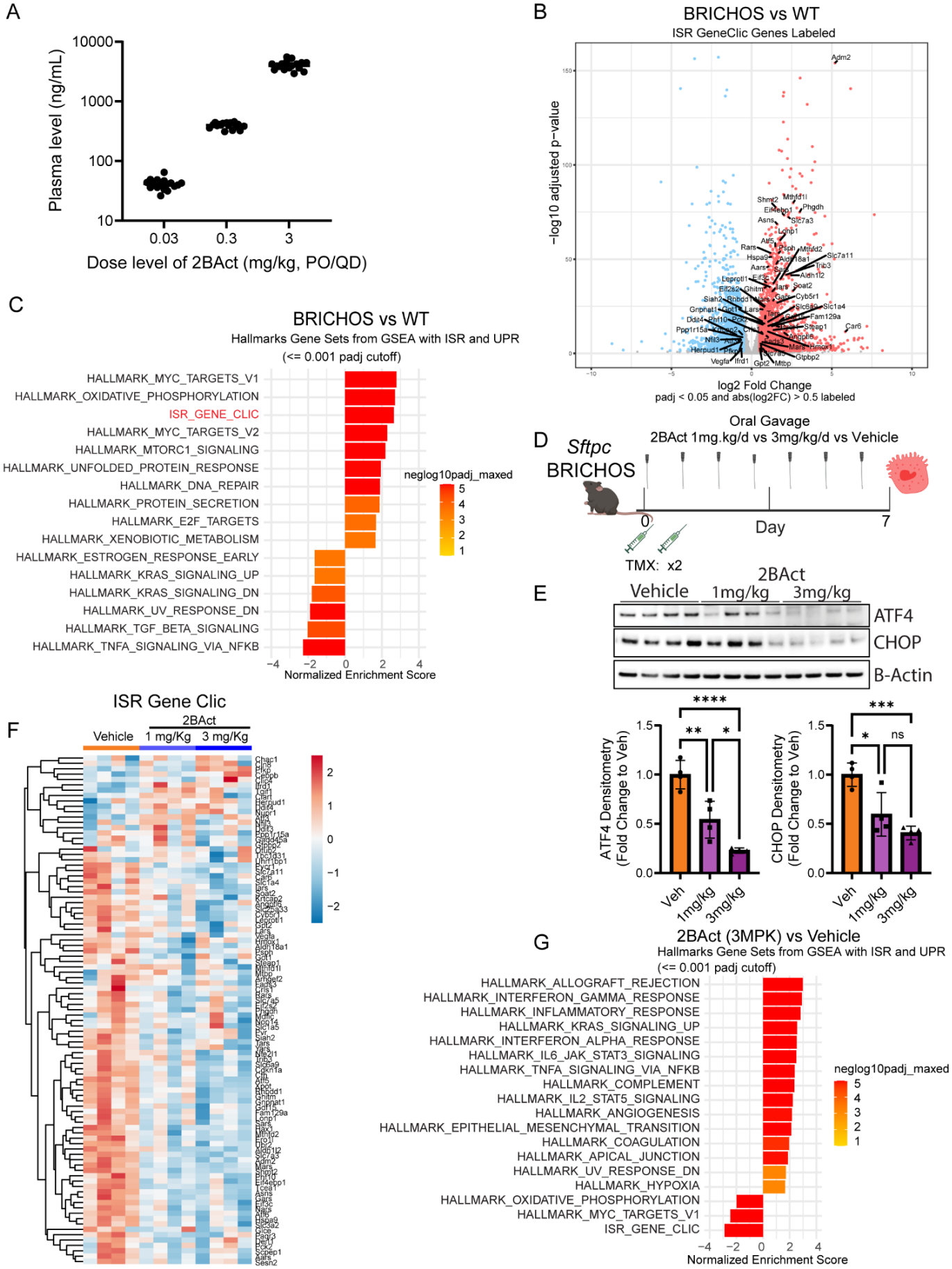
2BAct attenuates the integrated stress response *in vivo*. (**A**) Volcano plot showing the log2 fold change and adjusted p-values of the BRICHOS (*Sftpc^C121G^*) vs. WT differential gene expression from sorted AT2 cells at day 7 after IP tamoxifen injections. Significantly differentially expressed genes are shown in red (upregulated in BRICHOS AT2 cells) and blue (downregulated in BRICHOS AT2 cells) and significantly differentially expressed ISR gene CLIC genes are labeled. (**B**) Significantly enriched (adjusted p-value < 0.001) Hallmark and ISR, UPR gene sets comparing BRICHOS vs. WT differential gene expression from sorted AT2 cells. (**C**) Plasma levels of 2BAct measured by LC-MS/MS (n=17). (D) Schematic of the 7 day IP tamoxifen BRICHOS model with 2BAct treatment. (E) (top) Western blotting and (bottom) densitometry of sorted BRICHOS AT2 cells 7 days after IP tamoxifen for ATF4 and CHOP show decreased protein with 2BAct treatment (n=4). (F) ISR Gene Clic heatmap of AT2 RNA sequencing from sorted BRICHOS AT2 cells 7 days after IP with 2BAct or vehicle treatment. (G) Hallmark gene set enrichment analysis of AT2 RNA sequencing from the BRICHOS AT2s of 2BAct (3mpk) versus vehicle. P-values calculated P-values calculated with one-way ANOVA (panel E). p > 0.05, * p <= 0.05, ** p <= 0.01, *** p <= 0.001, **** p <= 0.0001.

**Supplemental 8:**
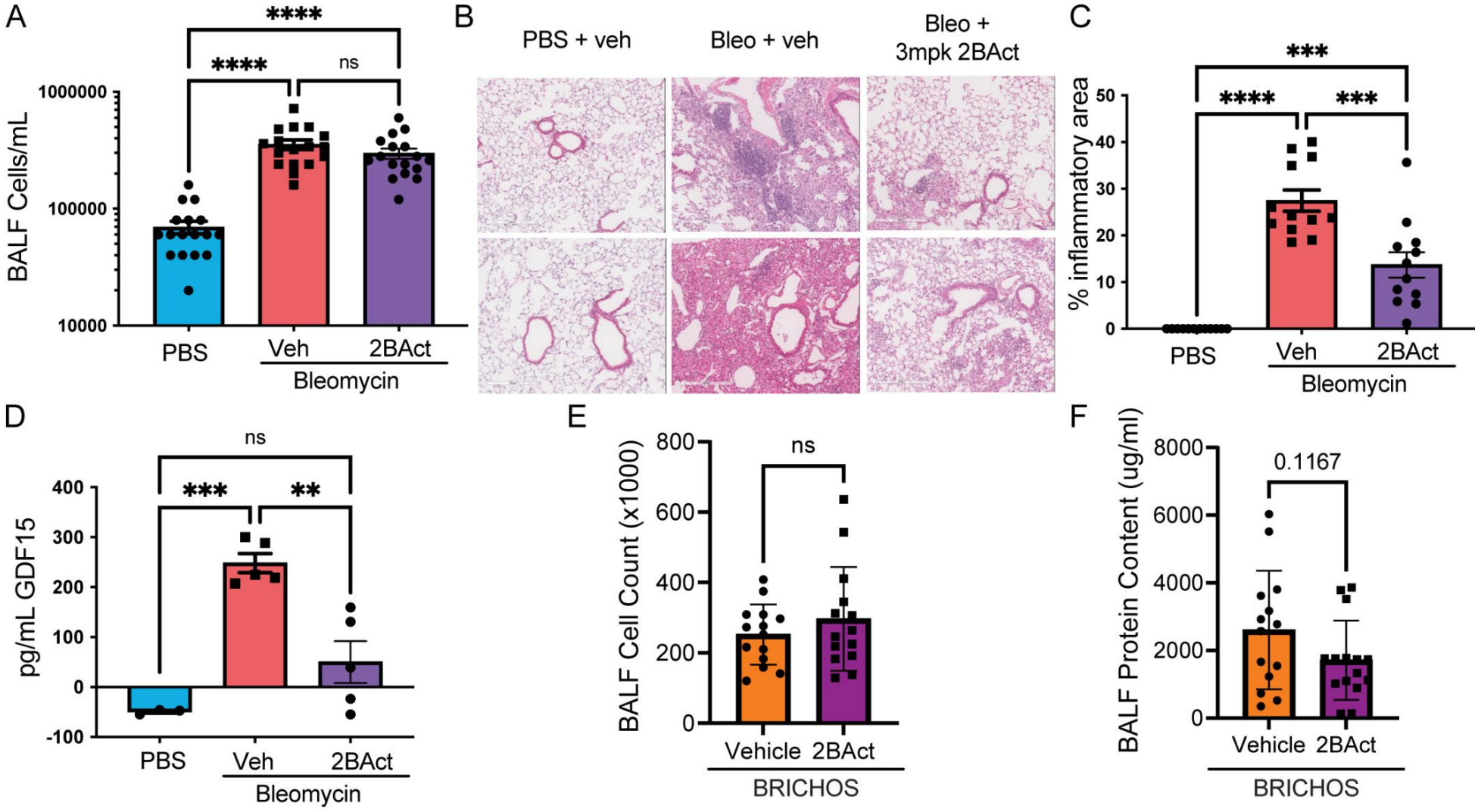
Impact of pharmacological ISR modulation on cellular infiltration and stress biomarkers in Bleomycin-induced injury and chronic BRICHOS mutant mice. (**A**) Quantification of total Bronchoalveolar Lavage Fluid (BALF) cell count showing a significant increase following 1U/kg Bleo that remains largely unchanged with 2BAct treatment (n=17). (**B**) Representative H&E staining of lung tissue sections and automated digital quantification of the percentage of inflammatory area (**C**), demonstrating that 2BAct significantly mitigates active parenchymal leukocytic infiltration in the 1U/kg Bleo model (n=12). (**D**) ELISA quantification of BALF GDF15 levels, showing that 2BAct treatment rescues the elevated GDF15 in the 0.5U/kg Bleo model (n=5). (**E**) BRICHOS mouse total BALF cell counts and (**F**) total BALF protein content are unchanged by 2BAct treatment. P-values calculated with one-way ANOVA (panels A,C,D) and two-tailed student t-test (panels E, F). p > 0.05, * p <= 0.05, ** p <= 0.01, *** p <= 0.001, **** p <= 0.0001.

**Supplemental 9:**
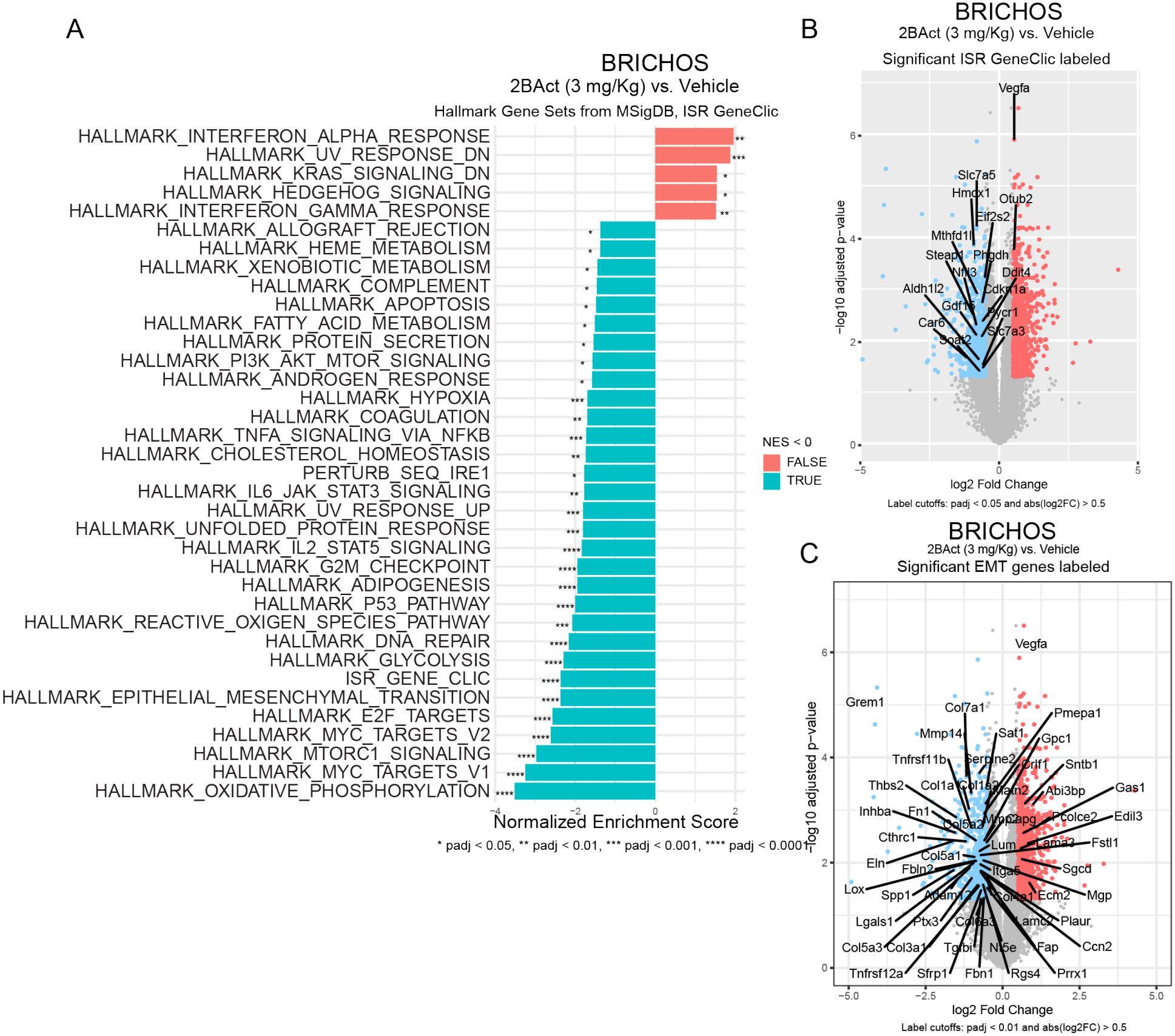
Broad transcriptomic suppression of metabolic, stress, and extracellular matrix programs by 2BAct in BRICHOS mutant lungs. (**A**) Gene Set Enrichment Analysis (GSEA) ranking normalized enrichment scores (NES) for Hallmark gene sets and the ISR Gene Clic signature in 2BAct-treated versus vehicle-treated BRICHOS lungs. (**B**) Volcano plot highlighting significantly altered genes belonging to the ISR Gene Clic signature following 2BAct treatment. (**C**) Volcano plot showing significant differential expression of genes contributing to the Hallmark Epithelial Mesenchymal Transition gene set. Adjusted P-values calculated with fgsea (panel A). p > 0.05, * p <= 0.05, ** p <= 0.01, *** p <= 0.001, **** p <= 0.0001.

**Supplemental Figure 10:**
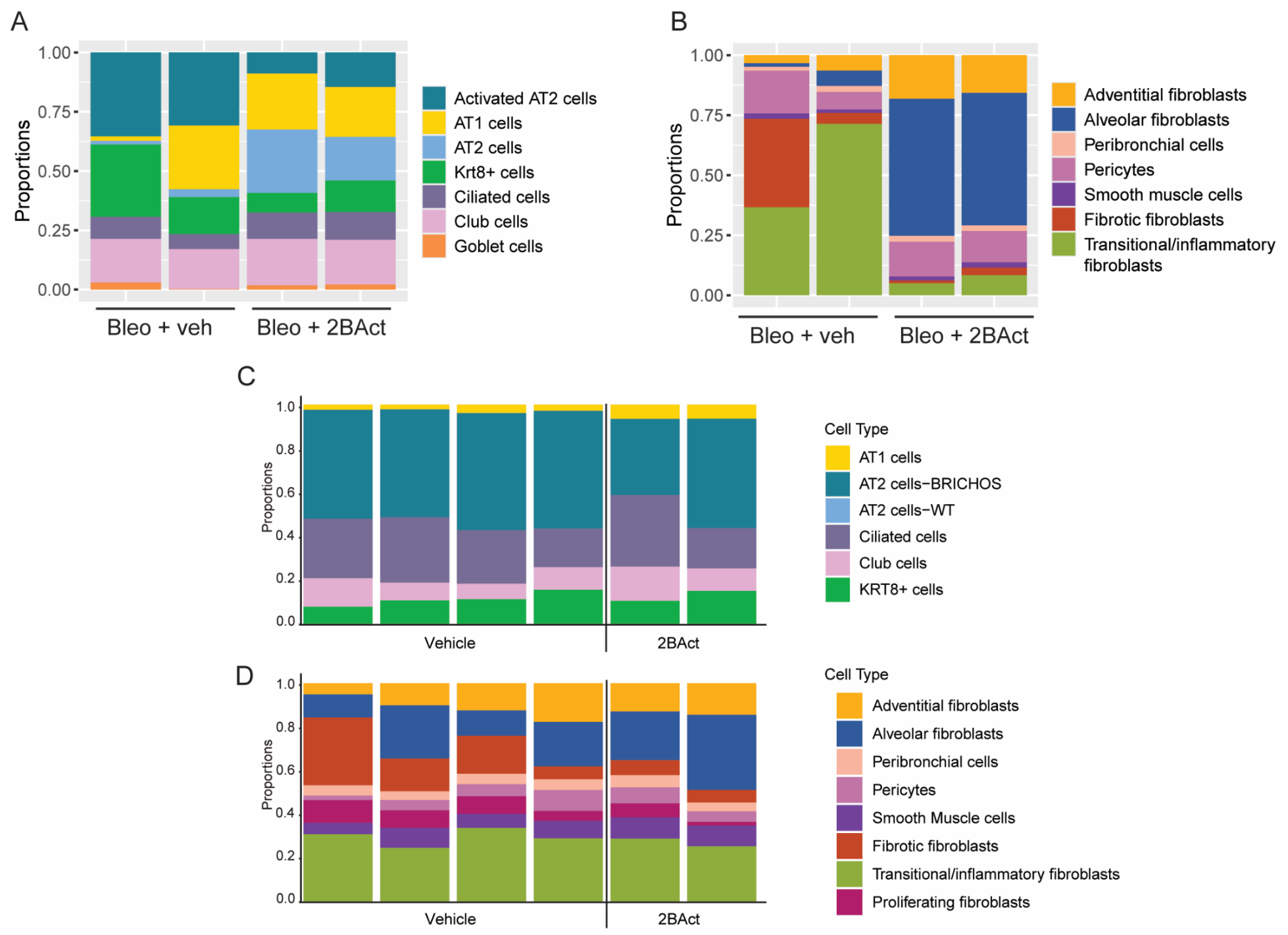
Biological replicates from Bleo and BRICHOS Epithelium and Mesenchyme. (**A**) Proportions of epithelial cell types and (**B**) mesenchymal cell types in the vehicle and 2Bact treated Bleo injured mouse lung. (**C**) Proportions of epithelial cell types and (**D**) mesenchymal cell types in the vehicle and 2Bact treated BRICHOS mouse lungs at day 42.

**Supplemental 11:**
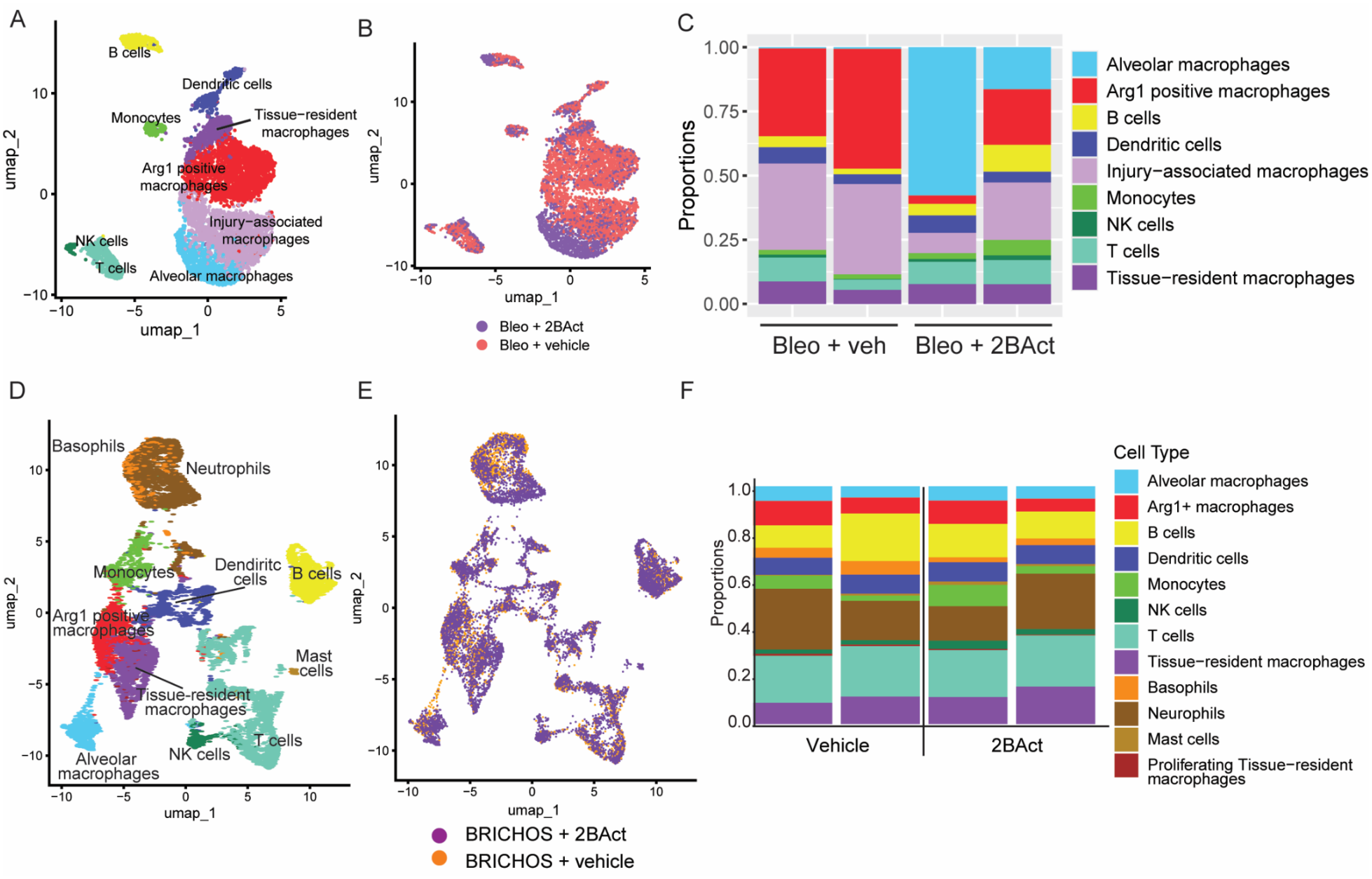
Cellular composition of immune cell subsets with 2BAct treatment. (**A**) UMAP of the immune cells from mouse lungs 14 days after IT Bleo shows separation of nuclei transcriptomes by cell type and vehicle (n=2) or 2BAct (n=2) treatment (**B**). (**C**) Stacked bar graphs showing the proportions of immune cell type in vehicle or 2BAct treated lungs. (**D**) UMAP of the immune cells from BRICHOS lungs shows separation of cell transcriptomes by cell type and vehicle (n=2) or 2BAct (n=2) treatment (**E**). (**F**) Stacked bar graphs showing the proportions of epithelial cell type in vehicle or 2BAct treated lungs.

**Supplemental 12:**
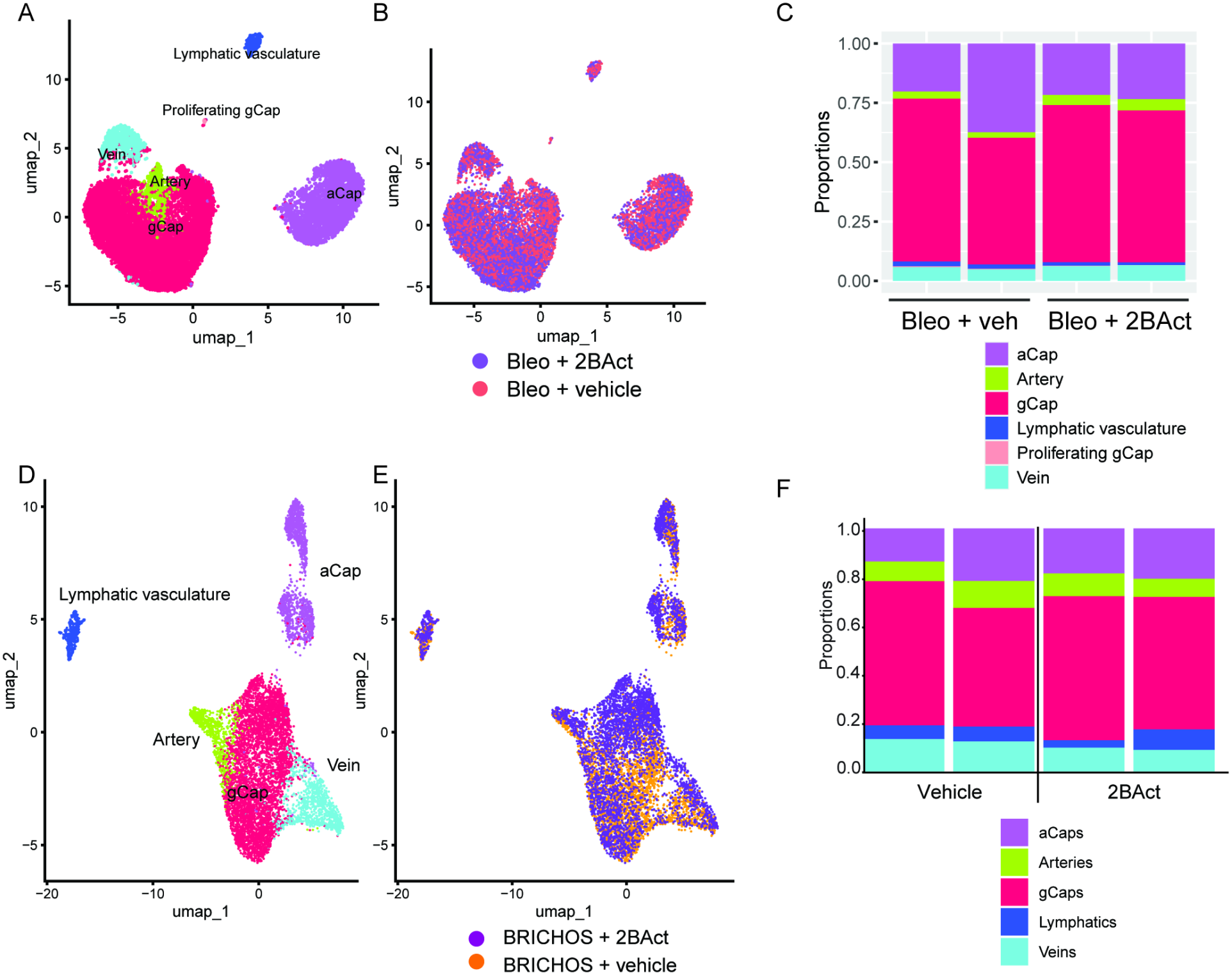
Cellular composition of endothelium cell subsets with 2BAct treatment. (**A**) UMAP of the endothelial cells from mouse lungs 14 days after IT Bleo shows separation of nuclei transcriptomes by cell type and vehicle (n=2) or 2BAct (n=2) treatment (**B**). (**C**) Stacked bar graphs showing the proportions of immune cell type in vehicle or 2BAct treated lungs. (**D**) UMAP of the endothelial cells from BRICHOS lungs shows separation of cell transcriptomes by cell type and vehicle (n=2) or 2BAct (n=2) treatment (**E**). (**F**) Stacked bar graphs showing the proportions of epithelial cell type in vehicle or 2BAct treated lungs.

**Supplemental 13:**
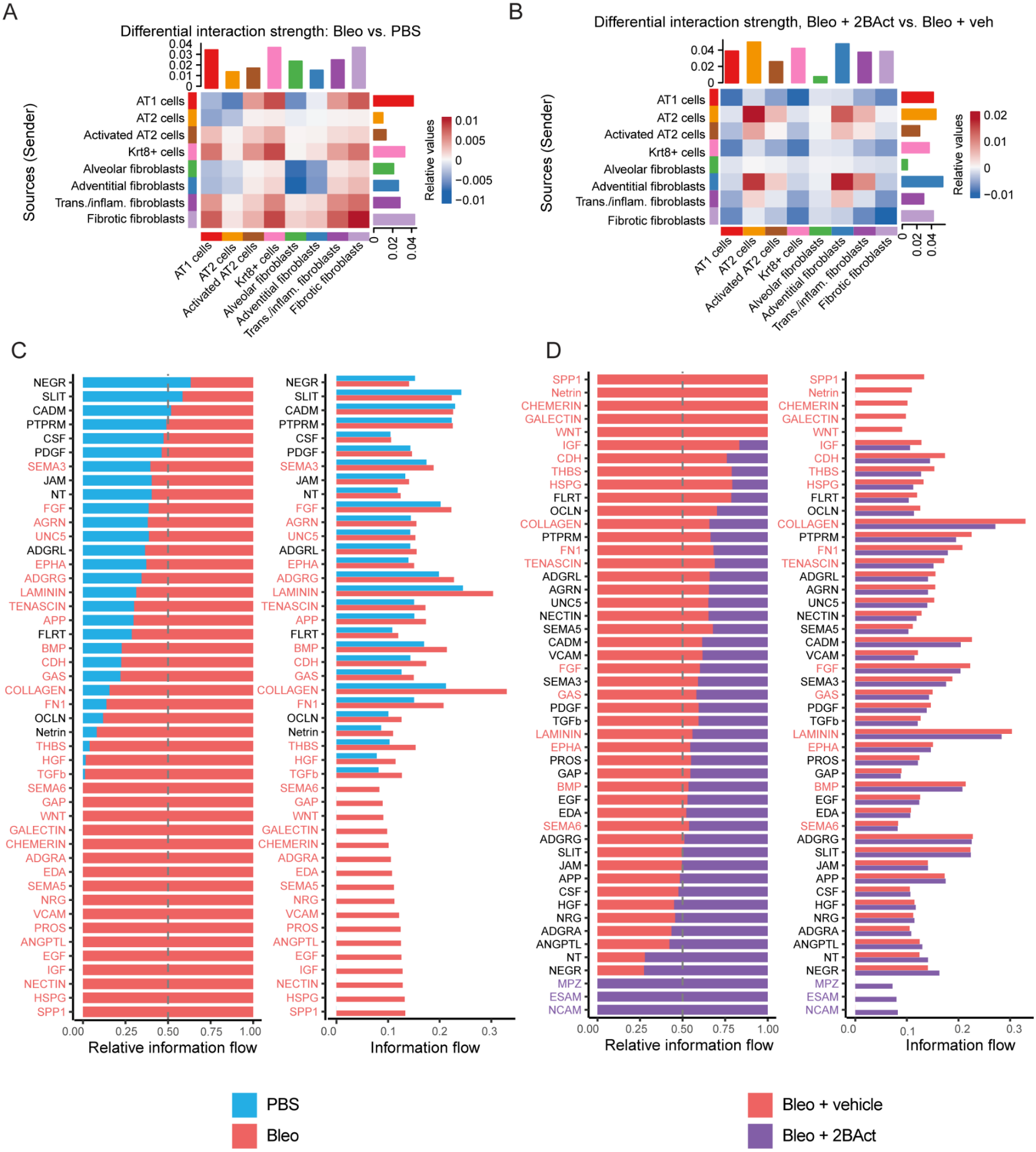
Alveolar epithelial and mesenchymal CellChat ligand-receptor analysis reveals restructuring of cell-cell communication networks following 2BAct treatment in Bleomycin model. (**A**) Differential intercellular interaction strengths between alveolar epithelial and mesenchymal cells in mouse lungs 14 days after IT Bleo or PBS. Accompanying bar plots represent the cumulative sum of outgoing (right) or incoming (top) signaling differentials for each defined alveolar niche cell type. (**B**) Differential intercellular interaction strengths within the alveolar niche in Bleo mice comparing vehicle or 2BAct treatment. (**C**) Bar plots displaying the relative (left) and absolute (right) information flow of inferred signaling pathways between PBS and Bleo. (**D**) Bar plots displaying the relative (left) and absolute (right) information flow comparing vehicle- and 2BAct treated Bleo mice lungs.

**Supplemental 14:**
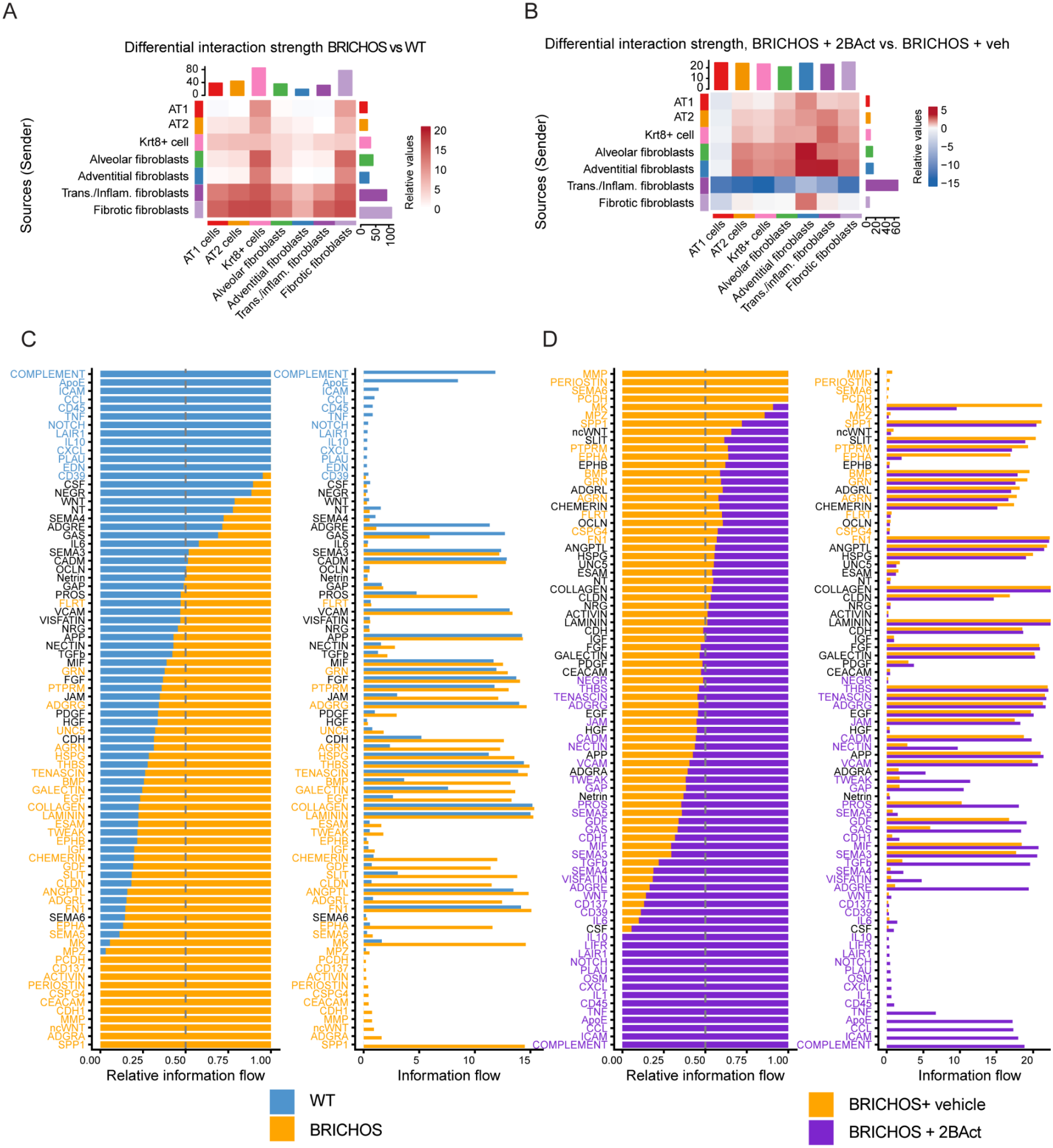
Alveolar epithelial and mesenchymal CellChat ligand-receptor analysis reveals restructuring of cell-cell communication networks following 2BAct treatment in BRICHOS model. (**A**) Differential intercellular interaction strengths between alveolar epithelial and mesenchymal cells in BRICHOS and WT mouse lungs at 7 weeks. Accompanying bar plots represent the cumulative sum of outgoing (right) or incoming (top) signaling differentials for each defined alveolar niche cell type. (**B**) Differential intercellular interaction strengths within the alveolar niche in BRICHOS mice comparing vehicle or 2BAct treatment. (**C**) Bar plots displaying the relative (left) and absolute (right) information flow of inferred signaling pathways between WT and BRICHOS. (**D**) Bar plots displaying the relative (left) and absolute (right) information flow comparing vehicle- and 2BAct treated BRICHOS mice lungs.

**Supplemental 15:**
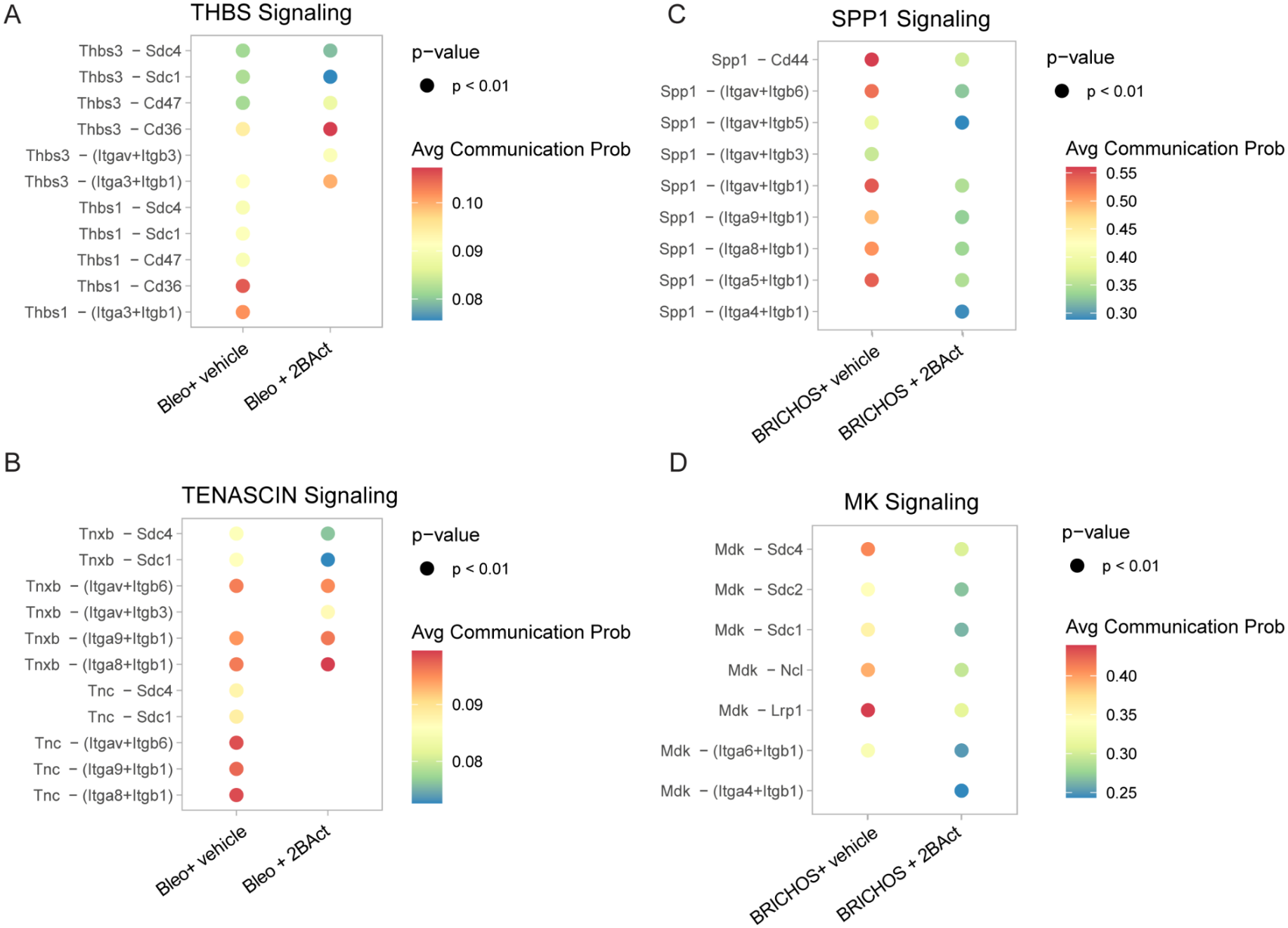
2BAct treatment suppresses specific pro-fibrotic ligand-receptor interaction pairs across matrisomal and fibrogenic signaling pathways. (**A-B**) Evaluation of individual ligand-receptor pairs within the THBS (A) and Tenascin signaling (B) pathways comparing Bleo + vehicle against Bleo + 2BAct treatment. **(C-D)** Evaluation of individual ligand-receptor pairs within the SPP1 (C) and MK signaling (D) pathways comparing BRICHOS + vehicle against BRICHOS + 2BAct treatment.

**Supplemental Figure 16:**
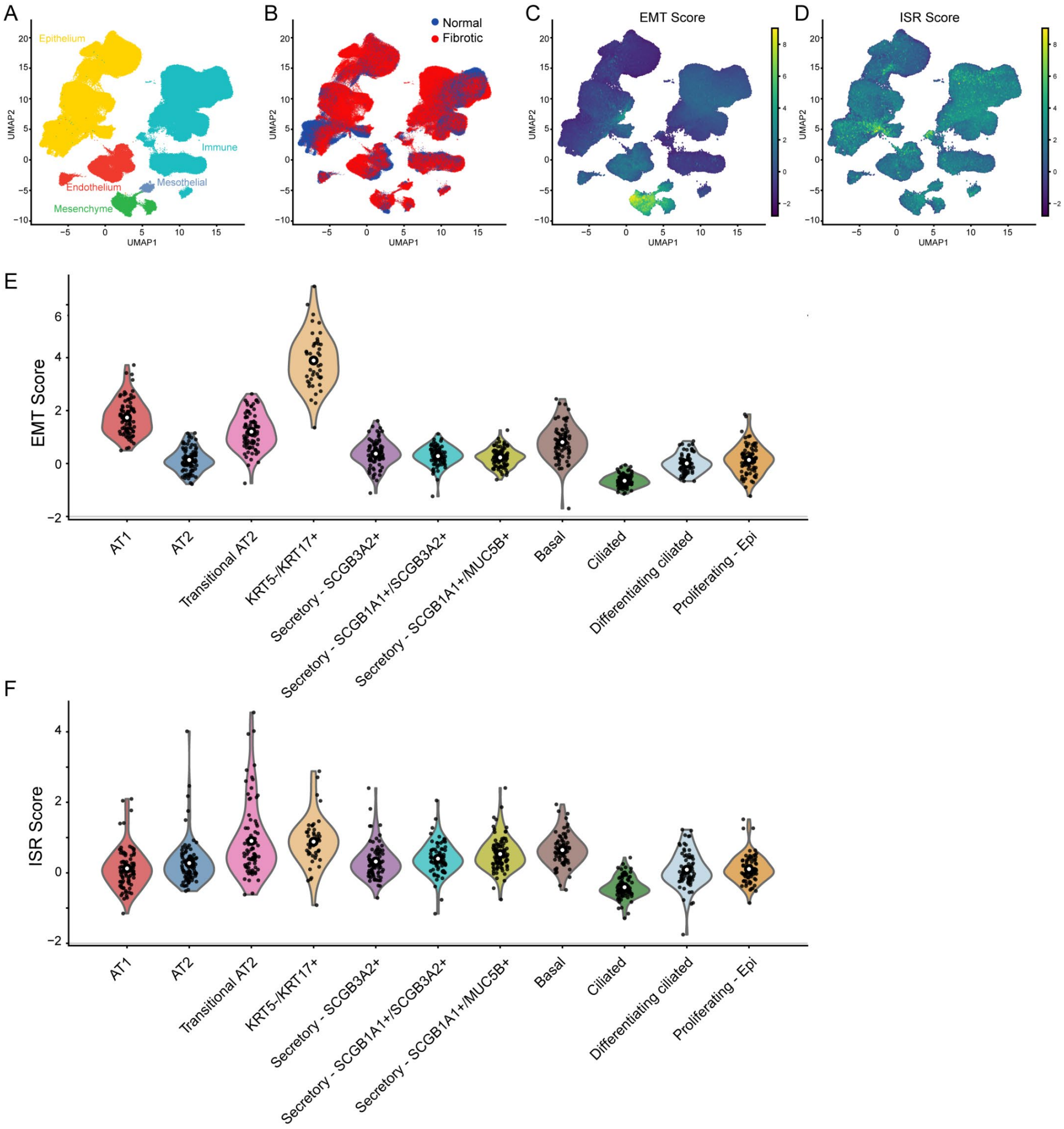
Integrated stress response and epithelial mesenchymal transition gene expression by donor lung epithelial cell type. (**A, B**) UMAP of scRNA-seq of lung cells from human donors (GSE227136) shows separation of cells by compartment (A) and normal vs. pulmonary fibrosis (fibrotic) donors (B). (**C, D**) Feature plots showing the UCell gene set scores for Epithelial-Mesenchymal Transition (EMT, C) and the Integrated Stress Response (ISR, D). (**E**) Violin plots showing Epithelial-Mesenchymal Transition (EMT) and (**F**) Integrated Stress Response (ISR) gene scores for all epithelial cell types. AUCell scores were averaged within each donor for each cell type, with each donor representing one biological replicate.

**Supplemental Figure 17:**
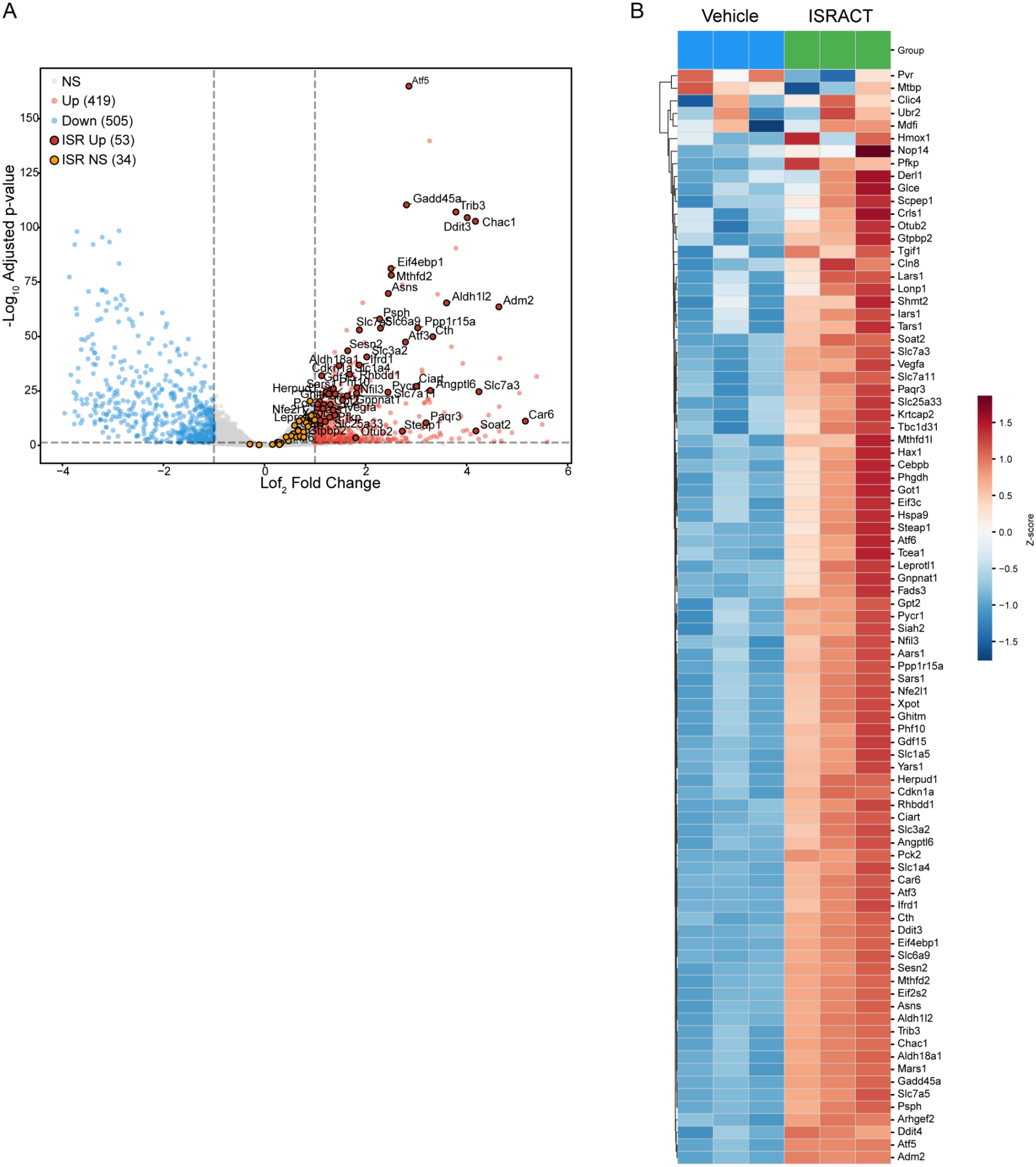
ISRACT activates the ISR in mouse AT2 alveolospheres. (**A**) Volcano plot of mouse AT2 cells grown in alveolosphere culture with ISR activation (ISRACT, 2.5 µM) from D12 to D14 annotated with ISR gene clic. (B) Heatmap of ISR gene clic in ISRACT and vehicle treated AT2s.

## SUPPLEMENTAL METHODS

### In vivo modelling

#### BRICHOS Model

Both male and female animals (aged 12-16 weeks) were utilized in all protocols. Mice were housed in an AALAC approved barrier facility at the University of Pennsylvania Perelman School of Medicine, and under Institutional Animal Care and Use Committee (IACUC) approved protocols (Protocol 807399). Generation of mice and TMX induced mutation expression was performed as previously described and detailed in the supplemental methods. Homozygous *Sftpc^C121G^* mice were achieved through crossing a *Sftpc^C121Gneo^* founder line with a *Rosa26^ERT2-Cre^* strain, B6.129-Gt(ROSA)26Sortm1(cre/ERT2)Tyj/J (stock no. 008463; The Jackson Laboratory) as previously described.(1, 2) Homozygous *Rosa26^ERT2-Cre^* mice expressing wild-type *Sftpc* treated with TMX were used as controls.

As previously described, for fibrosis modeling, BRICHOS mutation expression was achieved through oral gavage (OG) tamoxifen (TMX; Millipore Sigma) induction (dissolved in corn oil at 20 mg/mL) at 200 mg/kg in female mice and 230 mg/kg in male mice once weekly.(2) All mice were weighed once a week during the duration of the study and the weekly TMX dosing was adjusted accordingly. At 4 weeks into the model, BRICHOS mice were randomly selected to receive 2BAct (3mpk) or Vehicle for 3 weeks by oral gavage daily. At 7 weeks the mice were taken down for fibrotic outcomes and transcriptomics as below.

As previously described, for induction of acute AT2 UPR stress modeling (Supplemental Figure 9), BRICHOS mutation expression was achieved through intraperitoneal (IP) TMX at 200 mg/kg in male mice delivered in two consecutive days. All mice were weighed daily and BRICHOS mice were randomly selected to receive 2BAct (3mpk) or Vehicle daily from the first dose of TMX until takedown for analysis at day 7. On Day 7, AT2s were collected for analysis. To accomplish perfused whole lungs were diced using surgical scissors and digested in a Phosphate Buffered Saline (PBS; Mg^-^Ca^-^) solution supplemented with 50 units of DNase (Millipore Sigma) and 5 mg/mL Collagenase Type I (Thermo) at 37°C for 1 hour with frequent mechanical perturbation.(3) Cell suspensions were then passed through a 70 μm nylon mesh filter and red blood cells were removed using an ACK Lysis Buffer (Thermo). All cells were sorted using a CytoFlex SRT (Beckman) and cells were captured in ice-cold FACS buffer (0.1% BSA, 2mM EDTA, and PBS pH 7.4). AT2s were defined as (CD45-;EpCAM+;CD104-;CD200+) as preciously published.(4) RNA was isolated from freshly sorted cells using the RNeasy Mini Kit (Qiagen) following the manufacturer’s protocol and RNA quantification was performed using a NanoDrop One (Thermo Fisher Scientific). See below for RNA sequencing methods. For Western blot analysis, AT2 resuspended in cell lysis buffer (RIPA buffer and 1x Roche Complete Protease Inhibitor cocktail) and cellular debris was cleared by centrifugation (15,000 g for 10 minutes). Supernatants protein concentration was measured using Lowery assay and 10 μg of lysates were resolved by SDS-PAGE using Novex Bis-Tris gels (NP0301, Thermo Fisher Scientific), transferred to PVDF membranes (Bio-Rad), and blotted with primary antibodies for ATF4 (1:500, cell signaling, Cat#11815), CHOP (1:500, cell signaling, Cat# 5554) β-actin (1:10000, Sigma, Cat# A1978] followed by HRP conjugated secondary antibodies [Goat Anti-Mouse IgG (H+L), HRP conjugated ( 1:5000, BioRad, Cat# 0300-0108P), Goat Anti-Rabbit IgG (H+L), HRP conjugated ( 1:5000, BioRad, Cat# 5196-2504;). Bands detected by enhanced chemiluminescence (ECL2 80196 Thermo Fisher Scientific or WesternSure 926-95000, LI-COR) were acquired by direct scanning using an LI-COR Odyssey Fc Imaging Station and quantitated using the manufacturers’ software.

#### 2BAct plasma exposure

Plasma was collected 2 hours after the last dose of 2BAct (0.03, 0.3 and 3mg/kg via oral gavage). To precipitate proteins from the plasma, 20μL plasma added to 80 μL of acetonitril containing internal standard. The mixture was vortexed and centrifuged at 14000 rpm for 5 min. 80 μL of supernatant were mixed with 320 μL of water and the final solution was injected for LC-MS/MS analysis using a UPLC (Shimadzu) chromatographic system equipped with an AB Sciex QTRAP 6500 mass spectrometer. Chromatographic separation was achieved on the Kinetex C18 column 2.6um, 2.1*50mm,100A. The column was maintained at room temperature. Analyst 1.6 software packages (Applied Biosystems) were used to control the LC/MS/MS system, as well as for data acquisition and processing.

### Analysis of fibrotic outcomes

#### BRICHOS model

At 7 weeks, mice were taken down for analysis of fibrotic outcomes. Flexivent analysis for assessment of lung physiology as previously described. (5, 6) Whole lungs were fixed by tracheal instillation of 10% neutral buffered formalin (Sigma) at a constant pressure of 25 cm H_2_O. The Penn Vet Pathology Core Laboratory performed 6 μm sectioning of lung tissues and slides were imaged using an Aperio ScanScope Model: CS2 (Leica) at 40× magnification. Septal collagen was quantified as a mean area of positive picrosirius red (PSR) staining as a percentage of total septal areas as previously described. (7, 8) BALF was collected from mice using sequential lavages of lungs with five 1-ml aliquots of sterile saline. Cell pellets recovered from centrifugation were resuspended in 1 ml PBS and total BALF cell counts determined using a Z1 Coulter Counter (Beckman Coulter). Whole lung RNA was obtained from the 4^th^ lobe. Briefly, flash frozen lung was placed in RLT buffer and finely chopped and lung slurry was placed in Qiashredder Tube (Qiagen) and RNA was extracted using RNeasy Mini Kit (Qiagen). See below for RNA sequencing methods.

#### Bleomycin Model

At day 14 or 21 after bleomycin instillation, mice were euthanized for fibrotic outcome measurements. BALF was collected in a lavage of 500uL, followed by a 1mL lavage. After centrifugation, the 500uL lavage supernatant was used for GDF15 measurements. The pellet was combined with the 1mL lavage and used for BALF cell counts. GDF15 was measured by ELISA using the R&D Mouse and Rat GDF-15 Quantikine ELISA kit and a Molecular Devices SpectraMax i3x. For histology, the lungs were inflated with 10% neutral buffered formalin and fixed overnight. Slides were prepared from paraffin embedded lungs and Masson’s Trichrome or Hematoxylin and Eosin stained. Four different regions each of the left, cranial, middle and caudle lobes were used for the modified Ashcroft score in each animal.

### Transcriptomic analysis

#### Human dataset analysis

FASTQ files were downloaded from the Sequence Read Archive (SRA) for GSE227136, and was previously annotated with disease status and cell type. Our analysis was limited to what these authors previously defined as control and pulmonary fibrosis samples. Gene set analysis was performed using the AUCell module of SCENIC(9) using MSigDB Hallmark gene set collection(10) and ISR gene CLIC set described previously.(11)

#### Mouse Tissue preparation and library generation

For the BRICHOS model, a single cell suspension from BRICHOS + 2BAct, BRICHOS + Vehicle and wild type (WT) were obtained. Perfused whole lungs were diced using surgical scissors and digested in a Phosphate Buffered Saline (PBS; Mg^-^Ca^-^) solution supplemented with 50 units of DNase (Millipore Sigma) and 5 mg/mL Collagenase Type I (Thermo) at 37°C for 1 hour with frequent mechanical perturbation. (3) Cell suspensions were then passed through a 70 μm nylon mesh filter and red blood cells were removed using an ACK Lysis Buffer (Thermo). To enrich epithelial cells, each lung was coated with EpCAM antibody conjugated microbeads (Miltenyi Biotec). Microbead-coated cells were then passed through magnetic LS columns (Miltenyi Biotec) and EpCAM+ and EpCAM- pools were loaded onto individual GemCode instrument (10× Genomics; 2 each from BRICHOS + 2BAct, BRICHOS + Vehicle and WT. Single-cell barcoded droplets were produced using 10X Single Cell 3′ v3 chemistry. Libraries generated were sequenced using the HiSeq Rapid SBS kit, and the resulting libraries were sequenced across the 2 lanes of an Illumina HiSeq2500 instrument in a high-output mode. To supplement the in-house dataset, four publicly available samples were obtained from the Gene Expression Omnibus (GEO; accession: GSE273122). The samples included two WT and two BRICHOS samples (SRX25475634, SRX25475635, SRX25475636, SRX25475637). Raw FASTQ files were downloaded from the Sequence Read Archive (SRA) and processed through the same pipeline described below.

For the Bleo model, on day 14 after bleomycin, mice were euthanized via carbon dioxide asphyxiation, the lung perfused with ice cold PBS via the right ventricle of the heart and tissue snap frozen in liquid nitrogen. Nuclei suspensions were made from the cranial lobes following the 10x Chromium Single Cell Nuclei Isolation Kit. Nuclei were loaded on a 10x Chromium Next GEM 3’ v3.1 chip with a targeted recovery of 10,000 nuclei. Libraries were prepared using the Next GEM single cell 3’ kit v3.1 and sequenced on an Illumina NovaSeq6000 with the v1.5 chemistry sequencing kit.

#### Alignment and ambient RNA correction

For both models, reads were aligned to the mouse genome using Cell Ranger v7.0.0. BRICHOS model reads were aligned to the GRCm39-2024-A reference genome. Bleo model reads were aligned to mm10-3.0.0/GRCm38. Both models employed methods to mitigated ambient RNA contamination. For the BRICHOS model, the filtered and raw feature-barcode matrix outputs from Cell Ranger were used as input for SoupX v1.6.2. A preliminary clustering step was performed within SoupX to improve contamination fraction estimates, and ambient-corrected integer count matrices were exported as HDF5 files for downstream processing. For the Bleo model, the raw_feature_bc_matrix.h5 file was used as input for CellBender v0.3.0.(12)

#### Quality control and doublet detection

Downstream analysis for the BRICHOS model was performed in R v4.6.1 using Seurat v5.6.0. Analysis for the Bleo model was performed in R≥v4.2 using Seurat v5.2.1.(13) Doublet detection was performed prior to QC filtering. For the BRICHOS model, doublets were identified per sample using Scrublet v0.2.3 (accessed via the reticulate v1.47.0 interface) and scds v1.20.0 (cxds method). For the Bleo model, doublets were identified using scDblFinder v1.20.0.(14) Following doublet removal, quality control filtering was applied. For the BRICHOS model, cells were excluded if they contained fewer than 200 detected genes or fewer than 200 counts. An adaptive upper threshold was applied, excluding cells with genes or counts exceeding the median plus three median absolute deviations (MADs). For the Bleo model, nuclei were excluded if they contained fewer than 250 genes. Cells were additionally excluded if the mitochondrial gene fraction exceeded 10% (BRICHOS) or 5% (Bleo).

#### Normalization, integration, and clustering

For both models, counts were log-normalized using Seurat’s NormalizeData() function. Variable features (2000 for BRICHOS, 2500 for Bleo) were selected by variance-stabilizing transformation (VST), and these features were scaled and used for principal component analysis (PCA). The number of components used as input to Seurat FindNeighbors()and RunUMAP() was selected using Elbow Plots. Clustering resolution was selected using clustree v0.5.1 for the Bleo model.(15) The BRICHOS dataset was integrated using Harmony prior to neighbor graph construction and dimensionality reduction. Clustering was performed using Seurat FindClusters() at a resolution appropriate for each dataset.

#### Cell type annotation

Both datasets were subclustered by compartment (epithelial, mesenchymal, endothelial and immune) to annotate cell populations based on known marker genes and the cluster-specific genes that were identified by Seurat FindAllMarkers(). UMAPs were visualized with either Seurat or scCustomize v3.0.(16) Cell type frequencies were calculated using scProportionTest v0.0.0.9000.

#### Single-cell gene set analysis

Gene set activity at the single-cell or single-nucleus level was performed using UCell v2.16.0 (BRICHOS) and UCell v2.10.1 (Bleo) (9) with the MSigDB Hallmark gene set collection(10) (accessed via msigdbr v26.1.1 for the BRICHOS model), the ISR gene CLIC set described previously, and the IRE1 and ATF6 perturbation-seq gene sets.(11) Results from the gene set analysis are plotted on UMAPs using Seurat FeaturePlot() or scCustomize v3.0.167. They are also plotted as violin and box plots using Seurat VlnPlot() with per-animal median scores overlaid.

#### Pseudobulk differential expression and gene set enrichment analysis

To identify enriched gene sets at the compartment level, we performed pseudobulk analysis. The by compartment counts were summed with Seurat AggregateExpression() and genes were included if they had at least 0.1 cpm in three or more samples. Differentially expressed genes were calculated with DESeq2 v1.52.0 (BRICHOS) and DESeq2 v1.46.0 (Bleo) using the results() and lfcShrink(type = “ashr”) functions. (17) Gene set enrichment analysis of the pseudobulked data was calculated with fgsea v1.38.0 (BRICHOS) and fgsea v1.32.4 (Bleo) (18) using the MSigDB Hallmark gene set collection and the normalized enrichment scores for the significant gene sets were visualized in a heatmap with the pheatmap pheatmap v1.0.13 (BRICHOS) or pheatmap v1.0.12 (Bleo) package.

#### Ligand-receptor signaling analysis

Analysis of ligand-receptor signaling was performed for both models using CellChat v2.2.0.9001 with a random down-sampling of 500 cells or nuclei per cell type and all database categories except non-protein signaling.(19)

#### BRICHOS model AT2 and whole lung bulk RNA sequencing

AT2 and whole lung RNA collected as above and libraries prepared with the NEBNext Ultra II Directional RNA Library Prep Kit for Illumina. Reads were aligned with salmon v0.9.1 (AT2 cells) or STAR v2.5.3 (whole lung) to the mouse GRCm39 genome.(20, 21) Differential expression was calculated using DEseq2 v1.46.0 in R v4.2.(17) Gene set enrichment was performed with the R package fgsea v1.32.4(18) using the MSigDB Hallmark gene set collection(10), ISR gene CLIC set described previously(11), and the IRE1 and ATF6 gene sets.(22) Results were visualized with the R packages ggplot2 v3.5.2 and pheatmap v1.0.12.

### AT2 alveolosphere culture and ISR Stimulation

Lineage tracing of AT2 was initiated by dosing *Sftpc^CreERT2^*;*Rosa26^tdT^* mice (B6.129S-Sftpctm1(cre/ERT2)Blh/J stock no. 028054; The Jackson Laboratory and B6.Cg-Gt(ROSA)26Sortm14(CAG-tdTomato)Hze/J stock no. 007914; The Jackson Laboratory) with 200 mg/kg TMX (in corn oil) by intraperitoneal injections at 14, 12, and 10 days prior to cell digestion to single cell suspensions as above. AT2s were defined as tdT+ as preciously published.(4). Freshly flow sorted AT2s were resuspended at GFR-Matrigel at 100 cells/μL and 50 μL Matrigel droplets were plated in a 12-well plate (Falcon, 353043). Matrigel droplets were allowed to solidify for 30 minutes at 37°C. For media, a previously published AT2 alone maintenance media was utilized, composed of 3 μM CHIR99021 (Tocris, 442310), 1 μM BIRB796 (Stemcell, 598910), 1x Insulin-Transferrin-Selenium (ITS) (Thermo, 51500056), 200 ng/mL Primocin (InvivoGen, NC9141851), 15 mM HEPES (Thermo, 15630080), 1x Glutamax (Thermo, 35050061), 50 ng/mL hEGF (Gibco, 35050061), 5 μg/mL Heparin (Sigma, H3149), 1.25 mM N-Acetyl Cysteine (Sigma, A9165), 25uM FGF7 (Tocris, 251KG010), in Advanced DMEM/F12 (Gibco, 11330032).(23) For the first 2 days of culture AT2 maintenance media was additionally supplemented with 10 μM rock inhibitor (Y-27632 dihydrochloride, Sigma, 125410) and 10 ng/mL mouse TNFα (Biolegend, 575204). AT2 maintenance media was refreshed every other day for the duration of the experiment. On day 12 of culture, media was supplemented with 2.5uM ISRACT or vehicle. For AT2 RNA analysis, on day 14 the AT2-only organoid Matrigel was dissociated with 2mg/mL Dispase (Fisher, 50-112-8831) for 15 minutes. Organoids were then pelleted and resuspended in Accutase Solution (Stemcell Technologies, 07920) for 15 minutes and re-pelleted, followed by RNA collection using RNeasy Mini Kit (Qiagen) following the manufacturer’s protocol and RNA quantification was performed using a NanoDrop One (Thermo Fisher Scientific). See above for RNA sequencing methodology.

